# NPK synergy in *Arabidopsis*: phosphorus and potassium signals reprogram N dose-dependent gene networks and plant phenotypes

**DOI:** 10.64898/2026.12.10.772300

**Authors:** Will E Hinckley, Viviana Araus, Joan Doidy, Alessia Para, Manpreet Katari, Kranthi Varala, Tim Jeffers, Grace J Kim, Manuela Von Sneidern, Ji Huang, Hung-Jui Shih, Mikayla Spero, Jacopo Cirrone, Gabriel Krouk, Sandrine Ruffel, Shao-shan Carol Huang, Gloria M Coruzzi

## Abstract

Commercial fertilizers vary relative quantities of nitrogen (N), phosphorus (P), and potassium (K) to optimize plant growth. A landmark study by Murashige & Skoog (MS, 1962) established that N dose-dependent growth was synergistically affected by increasing P and K doses in tobacco callus. As this MS study defined the renowned MS growth medium, we were inspired to revisit this phenomenon of NPK synergy in the genomic era. To uncover the genes underlying combinatorial NPK responses in *Arabidopsis,* we assessed organ-specific transcriptome and phenotype data from *Col-0* seedlings grown in a factorial matrix of 24 NPK dose combinations; 6 N doses with 4 PK dose conditions. We found that plant N-dose responses synergistically integrate P and K cues at the transcriptome and phenotype levels. Specifically, increasing K promotes shoot growth in an N dose-dependent manner, indicative of N:K synergy. Such N:K synergy signals regulate expression tradeoffs between genes that are associated with either photosynthesis or defense. We also uncovered N:P:K synergy, wherein N dose responses depend on the relative abundance of P and K (e.g. PK balance). Our NPK gene-to-trait networks contain hub transcription factors (TFs) which emerge as key drivers of combinatorial NPK responses. Indeed, mutants of key network hub TFs exhibit misregulation of NPK dose-dependent gene expression and plant growth. Our MS media-inspired study of *Arabidopsis* N dose responses uncovered genes, TFs, and phenotypes that integrate synergistic NPK signals, and may inform the optimization of plant responses to commercial NPK fertilizers.

## Main

Nutrient mineral availability in soil can be highly variable and is limiting for crop production^1,2^. The main macronutrients affecting plant growth are Nitrogen (N), Phosphorus (P), and Potassium (K)^3^. Thus, a critical step in current crop management involves replenishing soils with NPK-based fertilizer. As overuse of NPK fertilizer negatively impacts the environment and human health, a goal in agriculture is to engineer plants that can grow with less nutrient input, but still achieve high biomass and seed yields^1,4^. The benefits of reducing NPK fertilizer application in agriculture are twofold: a decrease in energy and costs associated with fertilizer production^5^, and the reduction of nitrous oxide emissions and groundwater contamination by nitrates and phosphates ^6^. Understanding the system driving optimal NPK fertilizer use in plants is a necessity for developing a sustainable agriculture model^1^.

In a landmark study in 1962, Toshio Murashige and Folke Skoog (MS) published a systematic analysis of plant tissue growth in response to combinatorial nutrient treatments *in vitro*^7^. They found that co-varying macro- and micro-nutrient doses strongly affected tobacco callus biomass, which established the recipe for the widely used MS plant medium. Of particular importance, the MS NPK experiment revealed that increasing P and K supply enhanced callus biomass in specific N doses for “unknown reasons”. They concluded “that biological activity of any one substance not only varies with the dosage but depends greatly on the milieu in which it is placed”^7^. More recent studies support the phenomenon of macronutrient synergy, and show that N, P, and K act not only as nutrients, but also as dose-sensitive signals that interact to influence each other’s uptake and metabolism^8–15^.

Most current evidence for NPK interactions comes from studies examining nutrient crosstalk in pairs. N (mainly ammonium) is known to directly influence K uptake, and vice versa^16^. Physiological N:K synergy interactions have been further characterized in wheat and rice, where K helps mitigate growth inhibition caused by ammonium toxicity^17,18^. Genes responsive to N:K synergy are correlated to Root System Architecture (RSA) outcomes in rice seedlings^18^. Furthermore, *Nitrate Transporter 1.5 (NRT1.5)* was shown to have dual roles in K and N transport^19,20^. We previously demonstrated that nitrate and ammonium act as signals that synergistically interact with hormones in multivariate crosstalk networks^21^. Additionally, P starvation responses are regulated by N^22^, and are highly integrated with iron metabolism^23^. In Arabidopsis and *Oryza sativa*, nitrate activates both N and P metabolic responses via interactions between nitrate sensors and SPX-Family proteins^22,24,25^, and a reduction in N-uptake was linked to P-starvation responses in Arabidopsis^26,27^. Thus, while pairwise interactions among macronutrients are well established, how plants integrate simultaneous NPK signals has not been well studied at the genomics level.^28^ An important step in this direction was taken by Kellermeier et al.^9^, who measured RSA outcomes in a matrix of binary N/P/K/Sulfur (S) treatments combined with different light regimes. Microarray data from 8 NPK (low/high) conditions helped identify differentially expressed genes (DEGs) in roots responding to binary doses of NPK.

Herein, we expanded on this work, and designed a factorial NPK matrix that combines a continuous gradient of six (or nine) N doses with four binary P and K dose conditions. This factorial NPK matrix allowed us to chart a genomic blueprint of the gene expression underlying NPK dose-dependent *Arabidopsis* growth. With these data, we propose possible mechanisms explaining how P and K enhance biomass in certain N doses. Mirroring the 1962 MS study^7^, we found that P and K enhance *Arabidopsis* biomass in specific N dose conditions. Increasing P and K improves plant biomass, and increases plant N content, but is associated with lower overall accumulation of ammonium. Therefore, P and K may improve plant growth at certain N doses by buffering ammonium toxicity.

To uncover the genes underlying NPK-related growth outcomes, we found that transcriptome-wide N dose responses incorporate P and K signals both as individual cues, and as synergistic interactions. We found that *Arabidopsis* N dose responses are sensitive to the relative quantities of P and K (PK balance) at both the gene expression and phenotype levels. At the systems level, we linked NPK-responsive gene expression to trait outcomes using gene-to-trait co-expression network analyses. Moreover, our mutant validation for the network hub transcription factors (TFs) *bZIP11, HB7*, and *COL4* uncovered NPK condition specific effects on gene expression and plant phenotypes. Overall, we identified TFs that regulate N-dose dependent gene networks and phenotypes that depend on the quantities of P and K. This strategy uncovered a suite of molecular mechanisms that may be exploited to engineer crops with optimal yield at lower levels of NPK fertilizer, benefiting the environment, and reducing economic costs in agriculture.

## Results

In classic experiments on plant nutrition from 1962, Murashige and Skoog showed that specific combinations of N, P, and K doses lead to an increase in tobacco callus biomass “for unknown reasons”^7^. Herein, we uncover the genomic underpinnings of this NPK synergy effect in the model plant *Arabidopsis thaliana*.

### Revisiting the Murashige & Skoog NPK dose experiments in the genomic era

To revisit the original Murashige and Skoog experiments^7^ in the genomic era, we first asked how N dose dependent phenotypes are affected by P and/or K levels in Arabidopsis *Col-0* seedlings. To this end, we designed a matrix of 36 NPK treatments comprising nine N doses (0.1 - 80mM N, NH_4_NO_3_) combined with four binary low (lowercase) or high (uppercase) treatments: pk, pK, Pk, or PK. For P, the doses were 0.1 mM (low p) and 2.5 mM (high P). For K, the doses were 1 mM (low k) and 25 mM (high K) (**Fig. 1A, Supplemental Table 1**)^7^. NPK doses were selected based on qPCR analysis of established N, P, and K-related marker genes (**Supplemental Table 2**, see materials and methods). We then measured the biomass (dry weight) of wild-type Col-0 plants after 14 days of growth in this factorial NPK treatment matrix (**Fig. 1A**).

**Figure 1:**
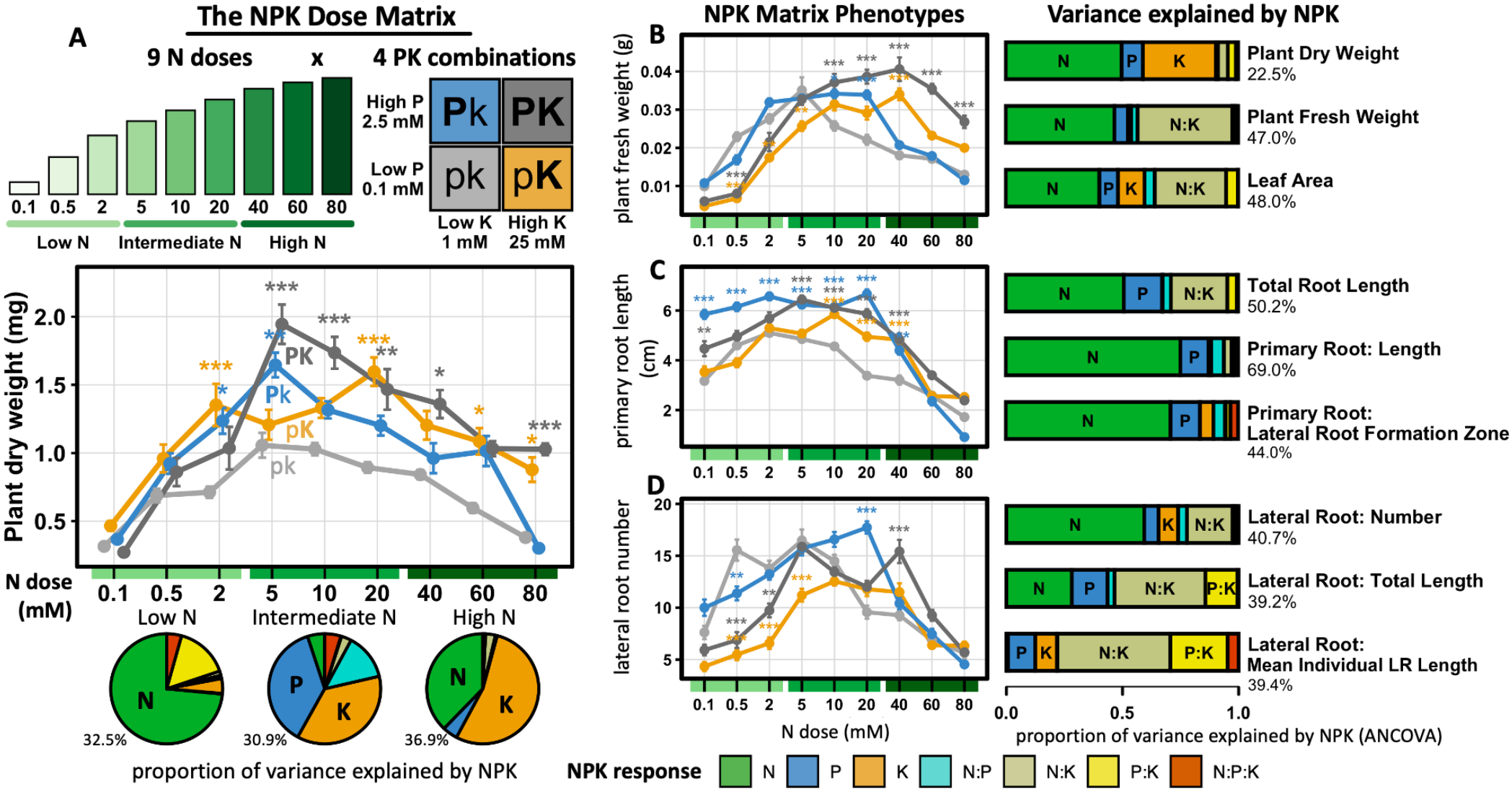
A factorial NPK dose matrix reveals *Arabidopsis* growth responses to NPK synergy. A) A factorial matrix of 36 combinatorial NPK dose treatments used for agar-plate based Arabidopsis seedling experiments. Dry weight was measured in individual Col-0 plants, using 12 plants per condition in each of three biological replicates; n = 36 plants per condition, mean and standard deviation is plotted, Asterisk shows significant differences relative to low pk conditions (ANOVA followed by Tukey’s post hoc test; *P < 0.05, **P < 0.01, ***P < 0.001). The proportion of variance explained by NPK treatments in low, intermediate, and high N doses are shown in pie charts. **B)** fresh weight, **C)** primary root length, and **D)** lateral root number, are plotted matching the formatting in A. Proportion of ANCOVA variance explained by NPK is plotted per individual trait, with quadratic modeling of N dose to account for the non-linear responses, separated by organ-type, and annotated by total % variance explained by NPK treatments.

We found that the influence of N dose on plant dry weight depends on P and K (**Fig. 1A**).

– **Low N doses**: Under N limitation (0.1-2 mM N), dry weight increases with N dose. Expectedly, ANOVA revealed that most biomass variance in N-limiting conditions is predominantly explained by increasing N-dose (**Fig. 1A**).
– **Intermediate N doses**: Under N sufficiency (5-20 mM N), optimal biomass is obtained by increasing P and K levels. Strikingly, biomass nearly doubles for plants grown in intermediate N doses in combination with high PK (dark grey line), compared to low pk conditions (light grey line) (**Fig. 1A**).
– **High N doses:** High N (40-80 mM N) significantly inhibit plant growth, though plants grown in high N/high K grow significantly better compared to plants in high N/low k (**Fig. 1A**).

Optimal plant growth was generally achieved at intermediate (sufficient) N doses (5-10 mM) when combined with high P and K supply. However, we found that shoots and roots respond differently to NPK signals^29^ (**Extended Data Fig. 1**). Shoot-specific traits are largely influenced by N dose and K, and synergistic N:K signals (N:K p-value = 6.8e-03, **Fig. 1B**). Synergistic interactions were tested for using an ANOVA that included interaction terms among NPK nutrients (for example, N:K synergy as a significant effect on N dose response that depends on K dose). Total root length is largely influenced by N dose, P, and the interaction of N with K (N:K). At an organ-specific level, primary root length is more strongly influenced by P signals (p-value = 1.3e-04, **Fig. 1C**). By contrast, lateral roots respond to more complex interactions between all three NPK nutrients (**Fig. 1D**), which is expected given their important role in nutrient foraging^30^. We also tested ANOVA within each N state: low, intermediate, and high N. We found a greater importance of N and K in low and high N doses, while more complex NPK interactions occur in intermediate N doses (**Extended Data Fig. 2**).

Our NPK phenotype results in *Arabidopsis* are similar to the findings in the original Murashige and Skoog study^7^, with important nuances (**Extended Data Fig. 3**). Both studies reveal that plant growth is significantly improved by increasing K at intermediate N doses (∼10-12 mM N). However, increasing P strongly dampened growth of tobacco callus in high N doses, which was not observed in *Arabidopsis* (**Extended Data Fig. 3)**. This divergence could be reflective of the original MS study being conducted on tobacco callus tissue^7^, while our experiments were conducted on whole *Arabidopsis* plant seedlings. In total, plant growth responses to increasing N dose are enhanced by P and K **(Fig. 1**)^7^. We next measured if the effects of P and K on N dose dependent plant growth are related to changes in N uptake.

### At high N-doses, high PK increases biomass and reduces ammonium accumulation

To better understand the effects of P and K (PK) on N-dose dependent plant growth, we measured dose-dependent N uptake using isotope-labelled **^15^**N (nitrate vs ammonia). We combined nine N doses of either ammonia labeled (**^15^**NH_4_NO_3_) or nitrate labeled (NH_4_**^15^**NO_3_) with low pk or high PK conditions. Experiments were performed in plate media, whole Col-0 seedlings that were dried after 14 days of growth were weighed for isotope analysis (**Fig. 2**). As expected, increasing N supply increases total N content and N accumulation (concentration) per plant (**Extended Data Fig. 4A/B**). Increasing PK in the media in high N doses increased total N content, but was associated with lower overall accumulation of N (**Extended Data Fig. 4**). Plants grown in High N doses, and High PK conditions took up more N. However, they grew large enough to dilute this increased N load to lower, and possibly more tolerable N concentrations, compared to plants grown in low pk conditions **(Fig 2A, Extended Data Fig. 4).** Importantly, we found that these “dilution effects” by increased P and K differ for nitrate versus ammonium accumulation.

**Figure 2:**
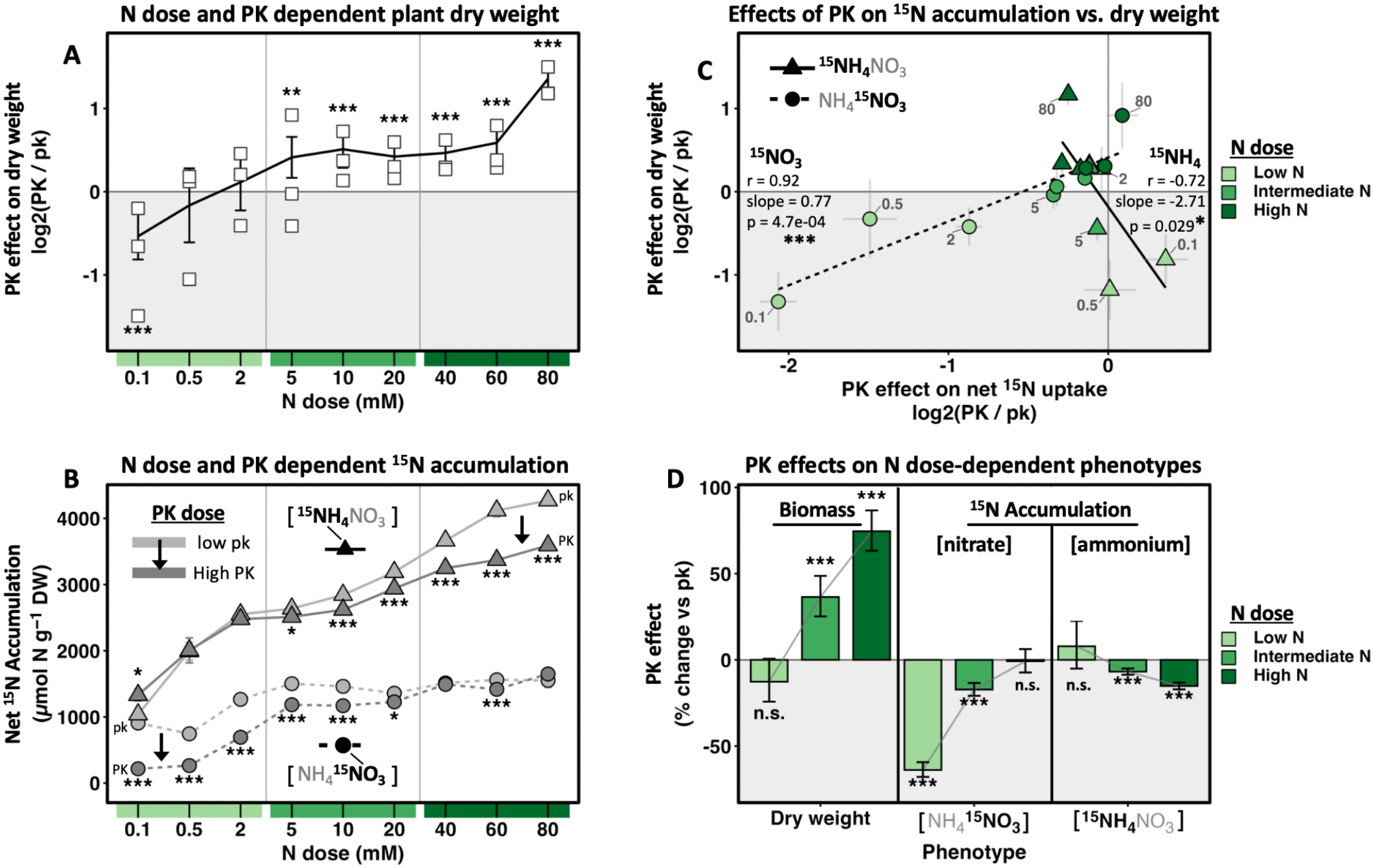
PK inhibition of nitrate versus ammonium accumulation depends on N dose. **A)** Effect of increasing P and K on N-dose dependent dry weight, showing the log2(PK/pk) conditional dry weight. Each point represents a separate batch of plants for dry weight measurements. Students T-test with BH corrections for multiple tests were used to compare PK to pk conditions. **B)** Net accumulation of ^15^NH_4_NO_3_ or NH_4_^15^NO_3_ across N-doses, where stars represent significant differences between low pk versus high PK by BH-corrected T-Test. Nitrate is shown with dashed lines and circles, while ammonium is shown with solid lines and triangles. **C)** Correlation between the effects of PK, as the log2(PK/pk), on dry weight (DW) versus the PK effect on nitrate or ammonium accumulation, where the inhibitory effects of P and K on nitrate uptake and dry weight in low N doses are significantly correlated. By contrast plants with PK-enhanced dry weight display lower ammonium accumulation. **D)** Percent change in nitrate accumulation, ammonium accumulation, or dry weight, by N dose category.

First, the concentration of nitrate plateaued around 5 mM N, where dry weight plateaus (**Fig. 1A**, **Fig 2B**). The accumulation of ammonium rose continuously with N dose (**Fig. 2B**). At lower N doses, high PK decreases the concentration of nitrate but does not affect ammonium (PK effect on NH_4_**^15^**NO_3_ < 10 mM N, p = 1.73e-05, **Fig. 2B**). At high N doses, this switches; Increasing PK lowers ammonium concentrations, while not affecting nitrate (PK effect on **^15^**NH_4_NO_3_ > 10 mM N, p = 1.34e-06, **Fig. 2B**).

In summary, increasing PK lowers the overall accumulation of N (**Extended Data Fig. 4A).** However, High PK specifically inhibits [*nitrate*] at *low* N doses, and specifically inhibits [*ammonium*] at *high* N doses (**Fig 2B**). We note that the inhibitory effects of PK on N accumulation switch from nitrate to ammonium around 5-10 mM N. This is the N dose at which the concentration of nitrate, and plant dry weight both peak **(Fig. 1A**, **Fig 2).** We consider this a switch from increasing N dose being growth promoting, to N becoming potentially toxic. This may explain why *decreases* in ammonium concentration by PK are associated with *increased* plant dry weight in high N doses (**Fig. 2C/D**). In summary, increasing PK with N dose engenders larger plants that better dilute increased ammonium content, compared to low pk grown-plants (**Fig. 2D**). P and K may improve biomass at high N doses by buffering ammonium toxicity, agreeing with previous studies which show that K alleviates ammonium toxicity^17,18,31,32^.

### The N-dose responsive transcriptome integrates P and K dose signals

We next sought to uncover the genes underlying PK-dependent N dose responses. We thus performed mRNA-seq profiling of roots and shoots from Col-0 seedlings grown in a matrix of 24 NPK treatment combinations (6 N doses x 4 PK conditions). We excluded extremely low (0.1 mM) and high (60 and 80 mM) N doses. This enabled us to focus on mRNA responses related to NPK synergy, while avoiding possible stress responses from extreme nutrient doses. We first used ANOVA to test the effects of factorial NPK treatments on the 59 KEGG N-uptake and metabolism genes **(Supplemental Table 3)**^33^. 57/59 N metabolism genes (97%, p = 1.4e-14) displayed significant gene expression responses to factorial NPK treatments in roots (**Extended Data Fig. 5A**). Shoots also showed NPK responses for 49/59 KEGG N-uptake/metabolism genes (83%, p = 2.8e-09) (**Extended Data Fig. 5B**). N dose, P, and K signals therefore regulate the expression of canonical N-metabolism genes (**Extended Data Fig. 5**).

We next asked how P and K signals influence N dose responsive gene expression, transcriptome wide. We used the following DESeq2^34^ formula to categorize root or shoot gene expression profiles in a full linear model, with model simplification:

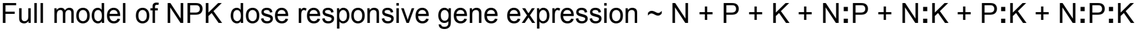

The Likelihood Ratio Test (LRT) in DESEq2^34^ was used to compare the full model to a reduced model that is missing a certain ‘test’ term (for full description, see Materials & Methods). By testing the effects of every term, on every gene, we were able to detect significant nutrient interaction effects on a genome-wide scale (**Fig. 3, Extended Data Figs. 6 and 7)**. We found thousands of genes that respond to individual N, P, and K nutrients, as well as genes that are sensitive to synergistic NPK dose signals **(Extended Data Figs. 6 & 7, Supplemental Table 4)**. Our analysis also identified Additive NPK response genes, as genes that respond to two or more NPK cues, but were not significant for any synergistic term in the model (**Extended Data Fig. 6D)**. For simplicity, we use N:nutrient to refer to synergistic interactions between N dose and other nutrients, being either P (N:P), K (N:K), or P and K (N:P:K) (**Extended Data Fig. 6D**).

**Figure 3:**
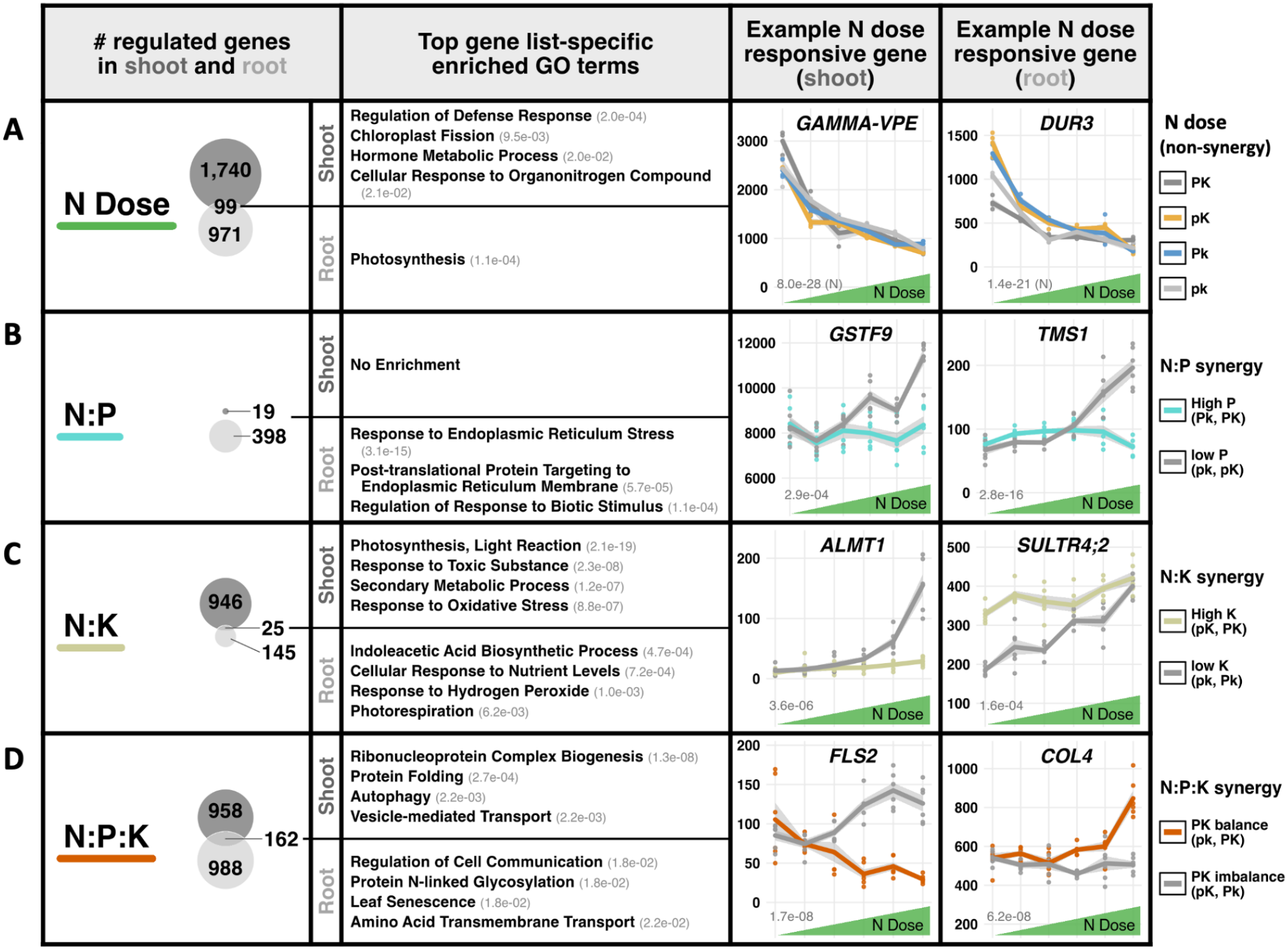
The N-dose responsive transcriptome is reprogrammed by P and K signals. The number of genes responding to **A)** N dose only, **B)** N:P synergy, **C)** N:K synergy **D)** or N:P:K synergy (PK balance vs PK imbalance) in shoot (top in dark grey), or roots (bottom in light grey). Top non-redundant gene ontology terms are shown. Example expression plots of NPK response genes in shoots (left), or roots (right) that plot DESeq2 normalized counts. Individual P and K doses are pooled by color categories shown on the right for visualization of synergistic responses. (For full datasets **See Extended Data Figs. 6 & 7**)

The resulting NPK-DEG lists and their respective sizes correspond well to NPK-related phenotype outcomes. For example, shoot traits are largely controlled by N dose and N:K input (**Fig. 1B**). N dose and N:K effects also predominate the shoot transcriptome: we identified 1,839 shoot N dose DEGs, and also 971 shoot N:K synergy DEGs (**Fig. 3A-C**), whose N dose response depends on K. By contrast, we uncovered relatively few shoot P (490 genes) or N:P (19 genes) DEGs (**Fig. 3B**). Phenotypic root system architecture (RSA) was controlled by complex integrations of P with N dose and K (**Fig. 1C,D**). Likewise, we found greater numbers of P (2,721 genes), N:P (398 genes), and N:P:K synergy (1,150 genes) responsive genes in roots, compared to those in shoot (**Fig. 3B,D**). Importantly, our model simplification analysis identified hundreds of N:P:K synergy genes whose N-dose response is sensitive to relative PK levels (**Fig. 3D)**. We refer to this as “P:K synergy”, including responses to “PK balance”. For example, gene expression of the TF *CONSTANS-LIKE-4 (COL4)*^35^ is induced by N dose only when P and K are relatively balanced (e.g. low p and low k (pk), or high P and high K (PK), **Fig. 3D**). By contrast, *COL4* expression is not induced by N dose when P and K are relatively imbalanced (pK and Pk, **Fig. 3D**). In shoots, the pattern-recognition receptor *FLS2* is only induced by N-dose when P and K are relatively imbalanced (pK and Pk, **Fig. 3D**). This highlights an important link between plant N-dose responses and defense signaling^36^, which our data suggests is influenced by relative P and K dose signals (**Fig. 3**). We also uncovered thousands of P:K synergy response genes **(Extended Data Fig. 6, Fig 3, Supplemental Table 4)**. However, we focused our study on how P and K can synergistically influence N dose dependent responses.

Some genes respond to the same nutrient cues in both roots and shoots, however a majority of the NPK-response genes are root or shoot specific (**Fig. 3**). Our model simplification analysis also identified genes that respond additively to multiple NPK nutrients, but not to their synergistic interactions (**Extended Data Figs. 6-8**). For example, our analysis revealed that the expression of the low affinity nitrate-transporter gene *NPF4.6/NRT1.2* is inhibited by both N + K in an additive, but non-synergistic manner (**Extended Data Fig. 7A**). Overall, our transcriptome analysis from plants grown across a factorial matrix of 24 NPK conditions revealed that gene expression responses to N-dose synergistically incorporate P or K signals (N:P, N:K), and are also sensitive to the relative abundance of P and K (N:P:K, **Fig. 3**).

### Distinct NPK gene expression responses *in planta* lead to unique functional enrichment

To define biological processes associated with NPK responses, we next mined our NPK DEG lists for gene ontology (GO) term enrichment. Genes responsive exclusively to N dose were highly enriched for GO terms related to defense and immunity, as previously reported^37^ **(Fig. 3A)**. Genes responding to N:P synergy in roots are enriched for immune system processes as well as endoplasmic reticulum (ER) stress (**Fig. 3B**). Of special interest are shoot N:K synergy responses that are highly enriched for photosynthesis genes, and genes related to oxidative stress responses (**Fig. 3C**). Notable N:K synergy genes associated with photosynthesis include *GLK1*^38^ and *LEA5*^39^. Genes sensitive to N:P:K synergy in shoots were enriched for translation and protein synthesis, terms related to growth, development, and stress responses^40^. We further characterized gene clusters that represent a diverse array of expression responses to various combinations of N, P, and K doses in both shoots and roots (**Extended Data Figs. 9 and 10**). Altogether, these analyses show that genes responsive to NPK synergy - the focus of our functional analysis - are enriched for different biological processes compared to genes responding to only N dose dependent signals.

### N:K synergy regulates photosynthesis versus defense gene expression trade-offs correlated to plant growth in the NPK matrix

To relate NPK mediated changes in gene expression with NPK dose-dependent plant growth, we built WGCNA networks (Weighted Gene Co-Expression Network Analysis)^41^. Transcriptome-wide count datasets (not NPK-DEG filtered data) were used to generate WGCNA co-expression networks in roots and shoots separately (See Materials and Methods). We next correlated WGCNA co-expression module eigengenes to trait outcomes in the same NPK matrix conditions. This analysis resulted in two transcriptome-wide gene-to-trait networks of NPK responses in *Arabidopsis* shoots (**Extended Data Fig. 11)** or roots **(Extended Data Fig. 12,** module memberships are listed in **Supplemental Table 4**).

In shoots, WGCNA modules enriched for N:K synergy genes are correlated to plant biomass and leaf area **(Fig. 4A).** We found that N:K synergy genes in module **S9** (S for Shoot) are associated with photosynthesis and are positively correlated to leaf area **(Fig. 4B)**. N:K synergy may therefore promote growth (photosynthesis). Notably, the role of N:K synergy genes depends on the context of other nutrients. In module **S9**, N:K synergy genes that cluster with *P*-response genes are *positively* associated with biomass (**Fig. 4C)**. By contrast, N:K synergy genes in the **S4** module cluster with *K* response genes and are *negatively* correlated with biomass. Given that the **S4** module is enriched for defense response genes, N:K synergy may also inhibit growth. Supporting this, we found a significantly divergent correlation between leaf area and ‘photosynthesis versus defense’ GO term enrichment, transcriptome-wide **(Fig. 4C)**. N:K synergy may therefore facilitate photosynthesis (growth) vs defense trade offs at the transcriptome level (**S4** versus **S9**). **S4** includes two core N uptake/metabolism genes *(NRT1.1* and *AMT1;1),* whose expression levels are repressed by high N and K doses in shoots (**Extended Data Fig. 13**). *NRT1.1* has previously been implicated in tradeoffs between growth and stress responses^42^. Additionally, decreased gene expression of the ammonium transporter *AMT1;1* in response to high N and K doses mirrors our finding of lower ammonium accumulation in plants grown in high N, and PK conditions **(Fig. 2B)**.

**Figure 4:**
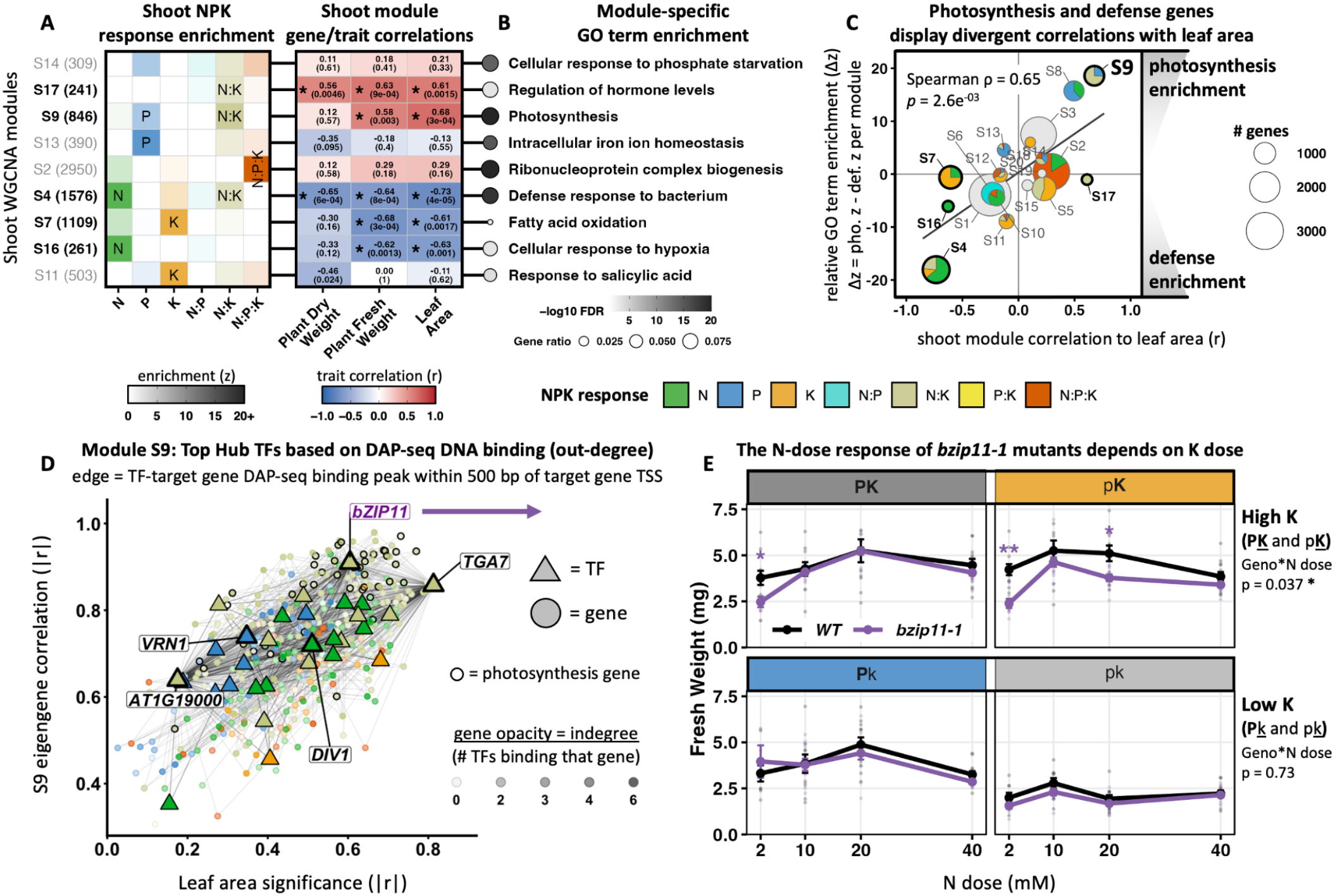
N:K synergy links shoot biomass to gene co-expression modules that counterbalance photosynthesis and defense. **A)** Shoot WGCNA gene-to-trait network modules, in conjunction with module-specific NPK gene set enrichment (enrichment Z-score). The number of genes per module is shown in parenthesis. Module specific trait-correlations from WGCNA are shown. **B)** The most significant GO term enriched in each module is shown. **C)** Plot of the correlation between the relative enrichment of Photosynthesis (GO:0015979) versus Defense (GO:0006952) in each shoot module, where the size of each point corresponds to the number of genes per module. **D)** For S9 the module eigengene correlation per gene is plotted against the gene significance for Leaf Area. Nodes are colored by NPK response, and circular nodes with black borders mark photosynthesis genes (GO:0015979). DAP-seq edges for 6 TFs are overlaid onto the network to denote S9 module TFs binding within 500 BP of the promoter of an S9 module target gene. TFs are shown as large triangles. Gene opacity denotes in-degree, so as genes become darker, they are bound by more S9 TFs. **E)** bzip11-1 or WT mutant fresh weight after 14 days of growth is plotted across N dose and PK conditions. An ANOVA modeling the Genotype*N dose effect was run in either high K or low k conditions to test for effects of K on N dose-dependent bzip11-1 shoot fresh weight.

As an example of how to mine the WGCNA networks, we focused on transcription factors (TFs) that may underlie the N:K dependent plant growth found in our study **(Fig. 1).** This focus is on genes underlying the effect of K-enhancement of plant biomass at intermediate N doses (5-20 mM N) in *Arabidopsis* seedlings which recapitulates the original Murashige and Skoog finding in tobacco calli (**Extended Data Fig. 3)**^7^. The WGCNA analysis enabled our finding of TF hubs that are trait correlated and also highly correlated to module eigengenes (**Extended Data Fig. 14)**. To better prioritize hub TFs, we functionally linked TFs to target genes within WGCNA modules using validated TF-DNA binding data from the *in vitro* DAP-seq database^43^. We overlaid DAP-seq TF-DNA binding between TFs and target genes within **S4** (defense module) and **S9** (photosynthesis module) using functions in the ConnecTF.org platform ^44^.

For the defense associated **S4** module, the top binding TFs (highest out-degree) include well established transcriptional regulators of plant defense: *WRKY25*, *WRKY33*, and *WRKY75*^45,46^. Another hub enriched for TF-DNA binding in **S4** was the TF *SPL9*. Recent DAP-seq analysis for SPL9 revealed enrichment for “RNAi-mediated antiviral immune response” conserved between *Arabidopsis* and wheat^47^. WGCNA hub TFs underlying defense signaling are thus responsive to N dose, K, and N:K synergy in shoots, and are negatively associated with biomass (**Extended Data Fig. 14)**.

From the growth side of the growth/defense tradeoff, TFs in the **S9** module are associated with processes that promote plant growth, such as photosynthesis (**Extended Data Fig. 14)**. *In vitro* DNA binding by the **S9** hub TFs bZIP11, TGA7, VRN1, and AT1G19000 was recently shown to be enriched in the promoters of light and N-dependent photosynthesis genes^48^. Of these, three TFs stood out in our analysis, whose expression profiles are correlated with leaf area and N:K synergy responsive photosynthesis genes; *TGA7*, *DIV1*, and *bZIP11* **(Fig. 4D).** TGA7 was recently shown to act as a shoot-to-root mobile TF that activates photosynthesis genes in the shoots, and activates nitrate-uptake related genes in the roots^49^. TGA7 also interacts with NPR1 to bind DNA, implicating TGA7 in Systemic Acquired Resistance (SAR)^50^. *DIV1* is a model-to-crop conserved TF regulator of plant nitrogen use efficiency (NUE), and *div1* mutants display improved NUE in *Arabidopsis*^51,52^. bZIP11 directly activates the gene expression of the glutamine-dependent asparagine synthetase *ASN1,* a core N metabolism gene^53^. bZIP11 is an established partner TF of bZIP1^54^, a central regulator of the N response network^55,56^ and of combinatorial N and light signals^57^. Similar to TGA7, bZIP11 is also a regulator of plant defense^58^. bZIP11 and TGA7 are both N:K synergy responsive TFs that are correlated to shoot growth in the NPK matrix, and may contribute to photosynthesis vs defense tradeoffs **(Fig. 4 and Extended Data Fig. 14)**.

To validate the proposed link between *bZIP11*, N:K synergy, and plant biomass, we grew *bzip11-1* mutants in a reduced NPK matrix of 16 conditions (4 PK conditions as previously described combined with 4 N doses, **Fig. 4E)**. We measured shoot fresh weight after 14 days of growth and found that the N-dose responsive growth of *bzip11-1* mutants depends on K dose. *bzip11-1* mutants are significantly smaller than WT specifically in high K conditions combined with low N doses (Genotype*N-dose ANOVA p-value in high K = 0.037). Therefore, *bZIP11* promotes plant growth responses to dose dependent N and K signals **(Fig. 4).**

We expanded our search for NPK-responsive hub TFs to all shoot WGCNA modules with significant trait correlations (**Extended Data Fig. 15).** Other modules of interest include the P-response enriched **S13** module. **S13** is associated with iron ion homeostasis and contains core iron TFs *bHLH101* and *bHLH39*^59^, highlighting the well established P and iron signaling crosstalk^23^. **S16** is enriched for N-dose and hypoxia response genes, and is negatively correlated to biomass (**Extended Data Fig. 15)**. *WRKY21* is a hub TF in **S16**, which we previously showed cooperates with the N-dose responsive TF HHO5 to co-activate defense and hypoxia-response genes in plant cells^37^. Our shoot WGCNA network analysis thus uncovered N dose responsive TFs that incorporate synergistic P and K signals, that are important for plant growth and stress adaptation responses **(Extended Data Figs. 11 and 15)**.

### Plant roots sense relative P and K levels via the N-dose responsive TF *COL4*

Additional examples of nutrient signal integration were found in the root WGCNA network. For example the **R12** module (R for root) is enriched for N:P synergy response genes, and is associated with phosphate starvation responses **(Fig. 5A)**. Similar to our findings in shoots, the expression of defense-related WRKY genes such as *WRKY25* and *WRKY33* in roots is correlated to trait outcomes in the NPK matrix **(R3,** primary root, **Extended Data Figs. 14-16)**. As an additional ‘case study’ of how to mine the WGCNA networks, we next sought to understand how N dose responses sense the relative abundance of P and K **(Fig. 5)**. We were especially interested in **R6**, wherein N:P:K synergy response genes are enriched for drought-related GO terms, and negatively correlate with primary root length **(Fig. 5B-C)**. Core **R6** hub TFs include the established abscisic acid (ABA) response regulators *HB7* and *COL4*^60,61^. The gene expression of both *HB7* and *COL4* responds to N:P:K synergy; both genes are induced by N dose in roots only when P and K are relatively balanced (PK balance, **Extended Data Fig. 17).** *HB7* and *COL4* were thus selected for mutant validation studies.

**Figure 5:**
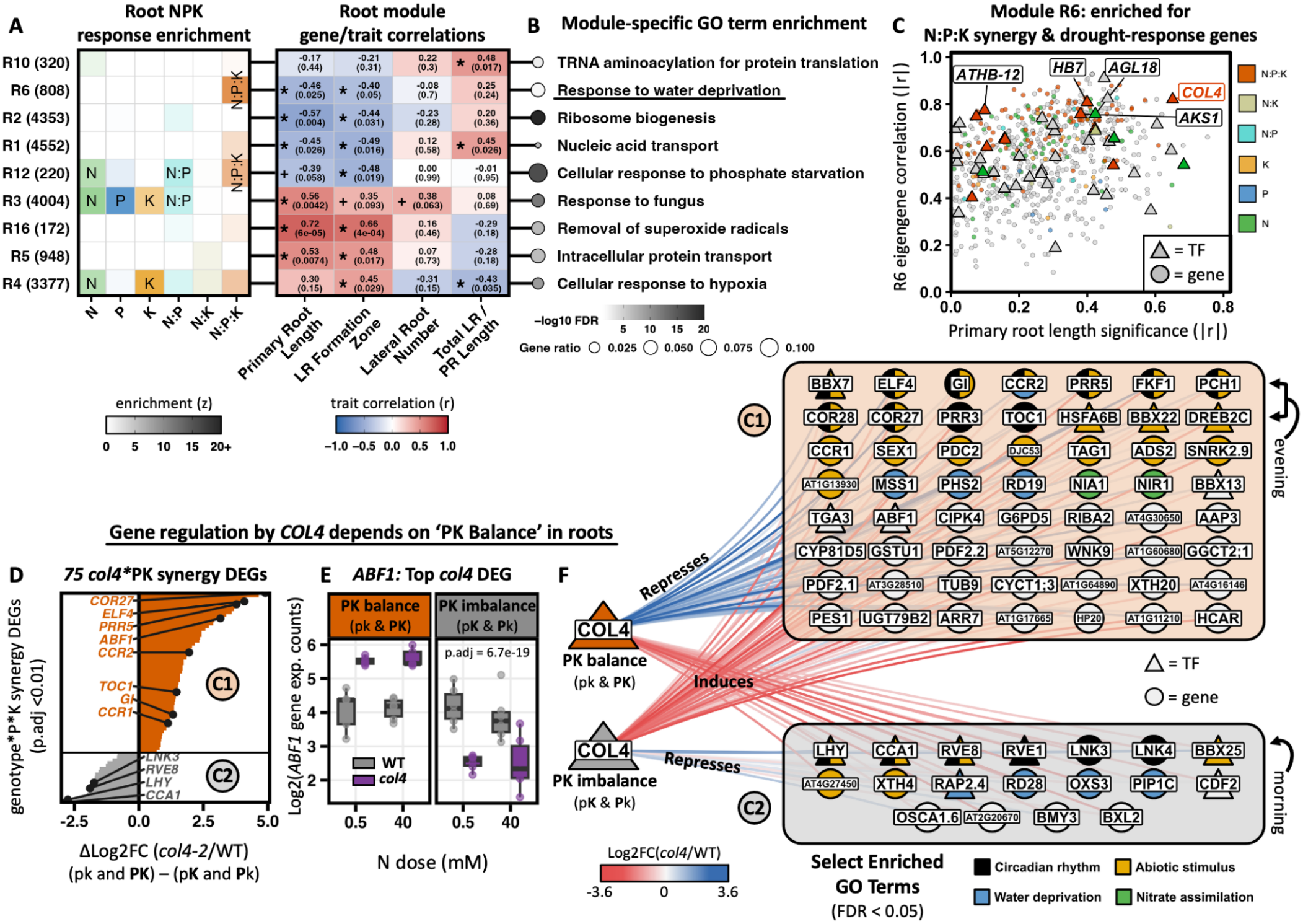
The N:P:K-responsive TF *COL4* regulates stress and circadian signaling in a PK synergy dependent manner in roots. **A)** Root WGCNA gene-to-trait network modules, in conjunction with module-specific NPK gene set enrichment. The number of genes per module is shown in parenthesis. Module specific trait-correlations from WGCNA are shown. **B)** The most significant GO term enriched in each module is shown. **C)** The R6 module is highlighted to uncover R6 hub TFs such as HB7 and COL4. **D)** The Log2FC of the 75 COL4 P:K synergy dependent DEGs in roots are shown, and circadian related DEGs are highlighted along with ABF1. **E)** Log2 normalized expression of DESeq2 normalized counts of the most significant col4-2 DEG (by adjusted p-value) ABF1 are plotted across N dose and PK balance conditions. **F)** The 75 col4-2 P:K synergy DEGs are plotted in a network, where the induction or repression of a COL4 target gene depends on the relative abundance of P and K (PK balance). Nodes are colored by GO term enrichment, and TFs are shown as triangles.

### *COL4* is important for integration of N dose and PK synergy signals in *Arabidopsis*

We next aimed to validate the link between N dose, P:K synergy, and primary root growth. To this end, we grew mutants of N:P:K TFs (*hb7-1* and *col4-2)* in a reduced NPK matrix (See Methods) representing a phenotype screen of over 2,000 plants **(Extended Data Fig. 18).** *hb7-1* mutant primary root growth depends on K dose (Genotype*K interaction p = 6.6e-04). We also detected a near significant Genotype*N dose*P interaction effect (p = 0.075), indicating HB7 may also be important for N and P dose responses in primary roots **(Extended Data Fig. 18A).** The root growth of *hb7-1* was not significantly influenced by P:K synergy signals (PK balance), we validated that HB7 promotes primary root growth in specific NPK conditions, especially in high P and high N doses **(Extended Data Fig. 18A)**.

Next, we found that primary root growth responses to N dose were significantly dampened in *col4-2* mutants relative to WT plants (ANOVA p-value for the genotype*N dose interaction effect = 3.0e-03, genotype p-value = 7.3e-29, **Extended Data Fig. 18B).** Importantly, the effects of *col4* mutation on shoot fresh weight depend on “PK balance” (ANOVA p-value for genotype*P*K interaction effect = 1.1e-09, genotype p-value = 7.4e-05, **Extended Data Fig. 18C)**. *col4-2* mutant shoots are significantly smaller than WT specifically when P and K are relatively imbalanced (Pk and pK). When P and K are relatively balanced (PK or pk), *col4-2* mutants are the same size as WT plants. Therefore, *COL4* is important for integration of N dose and PK synergy signals that are important for shoot biomass in *Arabidopsis* (**Fig. 5, Extended Data Fig. 18).**

We further validated the influence of COL4 on N dose and P:K synergy dependent signals at the genomic level. We did this by completing an RNA-seq analysis of root tissue collected from *col4-2* and wild-type Col-0 plants. Seedlings were grown under low and high N doses (0.5 and 40 mM N) combined with four PK conditions (PK, Pk, pK, and pk, **Extended Data Fig. 19**). We identified *col4-2* DEGs that depend on N-dose or P:K synergy using DESeq2^34^. We did not detect a strong genotype*N dose interaction effect in our dataset (12 DEGs, p.adj < 0.01), possibly related to only testing two N doses. However, we did uncover 75 genotype*P:K synergy DEGs **(Fig. 5D, Supplemental Table 5)**. For these 75 genotype*P:K synergy genes, expression responses to relative P and K doses (“PK balance” vs “PK imbalance”) depend on COL4 **(Fig. 5D)**. We visualized this phenomenon for *ABF1,* the most significant ‘COL4 PK synergy DEG. Consistent with *COL4* being central in a drought-response co-expression module, *ABF1* is a core regulator of plant abscisic acid (ABA) responses^60^. In WT plants, COL4 *represses ABF1* expression in PK balanced conditions (pk and PK); *ABF1* expression is higher in *col4-2* compared to WT, **Fig. 5E).** This response switches in ‘PK imbalanced’ conditions; COL4 *induces ABF1* gene expression in pK and Pk (*ABF1* expression is lower in *col4-2* compared to WT, **Fig. 5E)**. COL4 can either activate or repress target genes *in planta*, depending on the relative abundance of P and K supplied in the media **(Fig. 5)**.

The 75 ‘COL4 PK synergy’ DEGs are highly enriched for circadian rhythm genes (17 genes, FDR = 1.2e-19), including *TOC1*, *GI*, *LHY*, and *CCA1* **(Fig. 5F)**. We also found that the ‘COL4 PK synergy’ DEGs are enriched for abiotic response genes (34 genes, FDR = 8.1e-14), drought response genes (8 genes, FDR = 5.0e-03), and genes involved in nitrate assimilation (*NIA1*, *NIR1, FDR = 0.049*) **(Fig. 5F)**. Importantly, clustering of the ‘COL4 PK synergy’ DEGs separates circadian morning (C2) from circadian evening (C1) genes, meaning COL4 regulation of the circadian rhythm depends on the relative doses of P and K **(Fig. 5F)**. To link COL4 gene regulation to root growth outcomes in the NPK matrix, we demonstrated that genes regulated by COL4 in roots display significantly higher correlations to primary root length compared to non-COL4 DEGs **(Extended Data Fig. 20)**. Additionally, the genes regulated by COL4 in roots (significant for genotype term, but not dependent on P:K synergy) are significantly enriched for GO terms related to root growth and N responses **(Extended Data Fig. 20)**. In total, our analysis of gene regulation by *COL4* revealed the relative abundance of P and K can influence transcriptional regulation of the circadian clock, nitrate assimilation, and drought response genes *in planta* **(Fig. 5).**

## Discussion

Murashige and Skoog originally demonstrated that specific combinations of N, P, and K doses lead to an increase in tobacco callus biomass “for unknown reasons”^7^. Inspired by this study, we aimed to uncover the genomic underpinnings of this NPK synergy in the model plant *Arabidopsis*. Identifying genes responsible for improved biomass under lower N may have important implications for reducing environmental and financial costs of agricultural fertilizer.

Previous research has provided important insights into NPK nutrient interactions^8–15^. Herein, we have extended these studies to a systems level analysis of how N-dose responses are affected by P and K at the transcriptome-to-phenotype levels. Growing plants in the NPK dose matrix for 14 days ensured the gene expression captured better corresponds to phenotype outcomes, compared to transient experimental approaches. While our phenotype analyses show that *Arabidopsis* responds to NPK interactions similarly to tobacco calli, there are subtle differences in NPK-related growth responses between tobacco calli and *Arabidopsis* (**Extended Data Fig. 3)**, highlighting the importance of revisiting the MS study in a model plant in the genomic era.

One main difference between the MS study of N interactions with P and K^7^ and this current research is that P appears to have a stronger inhibitory effect on biomass in tobacco than it does in *Arabidopsis* (**Extended Data Fig. 3**). It is also important to note that *Arabidopsis* researchers have adapted the use of ‘half MS’, wherein a half dose of the suggested MS media salts are used, given the 60 mM N dose was initially developed for tobacco calli. Our results support that ‘half MS’ (∼30 mM N), is more optimal for *Arabidopsis* compared to the full dose (60 mM N, **Fig. 1A**). In fact, *Arabidopsis* biomass was more optimized at an even lower N dose (5-10 mM N), meaning a 0.25x to 0.3x dose of MS salts may be more optimal for *Arabidopsis* as long as other nutrients do not become limiting (**Fig. 1A**).

Both our study in *Arabidopsis* and the MS study in tobacco calli^7^ show that increasing K enhances biomass at intermediate N doses (5-20 mM N) (**Fig. 1, 2 & Extended Data Fig. 3**). Using ^15^N labeling experiments, we showed that nitrate concentrations plateau around 5-10 mM N, corresponding to the optimal N dose for *Arabidopsis* biomass **(Figs. 1 and 2).** Similar ‘plateaus’ have also been detected in the rate of gene expression response to N dose, which we previously modeled in *Arabidopsis* using Michaelis-Menten kinetics^15^. What emerged from our ^15^N experiments is that increasing P and K actually lowers the concentration of N in Arabidopsis seedlings **(Fig 2)**. In high N doses, increasing P and K lowers the net concentration of ammonium, possibly reflecting other studies which show K alleviates ammonium toxicity in high N doses^17,18^. Our results suggest that internal plant nitrate concentrations may be limiting plant growth, and PK enhanced biomass is associated with lower overall accumulation of ammonium in high N conditions (**Fig. 2**).

Our NPK study also uncovered evidence that such nutrient synergies may facilitate growth/defense trade-offs. Such tradeoffs have been validated previously, wherein jasmonic acid (JA) dampens photosynthesis and chlorophyll content^62^. Low k levels stimulate the expression of JA-response genes^63^, and increasing K modulates stomatal aperture and photosynthesis in an N dependent manner in other species^17,64^. N:K synergy response TFs such as bZIP11 and TGA7 emerged as possible regulators of tradeoffs between growth and defense. As validation, our mutant analyses show that bZIP11 promotes plant biomass specifically in low N doses and high K conditions (**Fig. 4E**).

Some NPK responsive genes identified in our *Arabidopsis* analysis are conserved in important crop species. For example, the expression of the TF *HOMEOBOX-7* (HB7) gene has previously been described to be predictive of Nitrogen Use Efficiency (NUE) in both Arabidopsis and maize^52^. Our current NPK study identified HB7 as an N:P:K synergy responsive TF, and *hb7-1* mutants display NPK condition specific primary root deficits (**Extended Data Fig. 18**). These results support that regulation of NUE in *Arabidopsis* and maize may be influenced by P and K signals via HB7. Importantly, as proof-of-concept, these experiments show that mutating a TF can elicit NPK condition specific phenotypes, and may later be useful for engineering of improved plant growth in sub-optimal NPK conditions.

Our results support that NPK nutrients are integrated in concert with other macronutrients. As an example, our WGCNA^41^ networks suggest that TFs known to regulate iron signaling (*bHLH39*^65^*, bHLH101*^66^) are sensitive to NPK signals and correlated to trait outcomes (**Extended Data Figs. 15 and 21**). Iron signals are likely integrated with NPK synergy, as central iron-metabolism-regulating TFs and lncRNAs are highly upregulated when biomass is most enhanced by P and K at intermediate N levels (**Extended Data Fig. 21**)^67^. Further experiments integrating iron dose are needed to comprehensively delineate relationships between NPK:iron signals and trait outcomes, though that type of question exceeds the scope of this study. Research describing iron/P interactions^23^ support our finding of iron-metabolism TFs belonging to WGCNA^41^ modules enriched for P response (**Extended Data Fig. 15)**. These studies show that primary root growth inhibition caused by P deficiency is a result of iron toxicity^23^. Interestingly, previous studies show that inhibition of root growth by low P can be alleviated by reducing iron levels^23^. This is a clear example of plant growth outcomes being controlled by relative nutrient balance, which mirrors our findings of gene expression responses to P and K nutrient balance.

Our analyses identified hundreds of genes for which the gene expression response to N dose is dependent on relative P and K doses, “PK balance” (**Extended Data Figs. 9 and 10).** We find this particularly interesting, as “PK balance” (e.g. low pk and high PK nutrient combinations) elicit the same N dose response. This is interesting from a genetic engineering perspective, and towards a mechanistic understanding of this phenomenon. For example, our gene networks and mutant studies suggest that COL4 regulates gene expression in response to “PK balance” synergy **(Fig. 5)**. Interestingly, clustering of the ‘COL4 PK synergy’ DEGs by Log2FC separates the circadian morning (C2), versus evening genes (C1). This finding suggests that relative P and K levels may influence COL4 regulation of circadian signaling **(Fig. 5F).** In support of this, COL4 regulates core circadian genes such as *CCA1* **(Fig. 5)**, which was previously validated to be a core TF in an organic N-regulatory network. We previously showed that N-regulation of CCA1 represents a mechanism of nutrient input affecting the circadian clock^56^. COL4 may therefore be a regulatory axis between synergistic macronutrient dose signals and circadian rhythm regulation.

In total, our study uncovered a multitude of gene expression and trait responses to synergy among NPK nutrients in *Arabidopsis*. We highlight examples of P and K enhancing N dose-related changes in gene expression and plant growth. Our mutant validation studies uncovered novel regulators of NPK dose dependent plant growth. We validate that transcriptional regulation of N dose responses by COL4 depends on relative PK doses, as an example of combinatorial nutrient signal integration by a TF. In summary, this systems biology level look into PK-dependent N-dose responses reveals that *Arabidopsis* integrates combinatorial NPK dose signals to influence plant growth and metabolism. The genes and information from this study may aid the engineering of improved plant growth at lower N-levels, which could in turn mitigate the environmental impact of NPK fertilizer applications.

## Methods

### Development of a factorial N-dose by PK Treatment Matrix

We selected N doses to span N limitation (0.1-2 mM N), N sufficiency (5-20 mM N) and High N doses (40-80 mM N). We selected high P and high K doses based on their established concentration in MS media^7^. High P and K doses were maintained at 25X concentration relative to low P and K doses to keep the magnitude of nutrient depletion the same for P and K across studies. We then mined literature for Arabidopsis mineral nutrient depletion experiments and selected 14 sentinel nutrient depletion marker genes that were all shown to be transcriptionally upregulated in response to N, P, or K depletion **(Supplemental Table 2)**^56,68–75^. *Arabidopsis* Col-0 seedlings were grown for 11 days in basal media composed of 5mM N, 2.5mM of P, 25mM of K, 3mM of Ca, 6mM of Cl, 1.5mM of Mg, 1.5mM of SO4, 0.5g/L of MES Hydrate, 100mL/L of micronutrients (Sigma number: MO529), 1mL/L of vitamins (Sigma number: M3900), and 1% of Noble Agar (Sigma number: A5431). Individual plants were then transferred either to fresh basal media plates or NPK depletion plates (3mM of Ca, 6mM of Cl, 1.5mM of Mg, 1.5mM of SO4, .5g/L of MES Hydrate, 100mL/L of micronutrients, 1mL/L of vitamins, and 10.0g/L of Ultrapure Agar). RNA was isolated from shoots and roots separately using the Qiagen RNeasy kit one to four days post seedling transfer. After cDNA synthesis (ThermoScript RT-PCR, Invitrogen with poly(dT)), we used qPCR to quantify the expression of the sentinel NPK depletion transcripts **(Supplemental Table 2).**

Our analyses show that these sentinel markers for single nutrient depletion are upregulated in response to simultaneous depletion of all three NPK nutrients **(Supplemental Table 2).** More importantly, this shows that gene expression responses to NPK depletion occur in a matter of days, which led us to choose a 14 day growth period for detecting gene expression and phenotypic responses to combinatorial NPK treatments in seedlings. Once low vs high nutrient doses were established, final dosage calculations were completed with ARS-Media software^76^, a chemical design program to determine salt formulations for the 36 different NPK combinations, while all other inorganic ions were maintained at the same amount as in the original MS medium, using 1X MS micronutrients (Sigma M0529). Resulting NPK doses and recipes are listed in **Supplemental Table 1**.

### Plant Growth

Arabidopsis seeds, Col-0 ecotype were sown on agar plates containing a factorial matrix of 36 NPK treatment combinations (see **Fig. 1A**). Mutant analyses used ‘reduced NPK matrices’; the same four PK dose conditions were used across all experiments in this study, but some experiments used fewer N doses, which are shown in their respective figures. The one exception to this is the 15N experiments, which used only two of the PK dose conditions, which are described below. We supplemented the plates with 1X MS vitamins (Sigma M3900) and MES hydrate (0.64 g/L of media) (Sigma Aldrich). The pH was adjusted to 5.7 using 1.0M HCl or NaOH (Sigma). Agar was added to generate 1% agar plates, and after autoclaving, we added 50 ml of media to each square plate. Seeds were surface sterilized with chlorine gas from mixing bleach (Clorox) and HCl in a sealed chamber for 3 hours and then stratified at 4°C for 48 hours. Seedlings were grown vertically for 14 days at 22°C with a 16-h/8-h light/dark cycle and a light intensity of 50 μmol m^-2^s^-1^. At harvest, plants were imaged using a document scanner (Epson Perfection V350) at 300dpi for individual trait measurements and RootScape analyses.

### Plant phenotype Analyses

Dry weight was measured in individual Col-0 plants, using 12 whole seedlings per condition in each of three biological replicates; n = 36 plants per condition **(Fig. 1A).** Whole seedlings were dried after 14 days of plant growth in the NPK matrix for dry weight analysis using a Mettler Toledo scale (Mettler Toledo XS64) **(Fig 1A)**. Rosette (leaf) area was quantified using ImageJ software^77^ (https://imagej.nih.gov/ij/). 12 individual plants per replicate were quantified for each condition. Root phenotypes from the same plates were quantified in imageJ/Fiji^78^; individual trait analysis were measured by RootScape using the “AAMToolbox” MATLAB plugin described in Ristova et al.^79^ Twenty landmarks (six primary and 14 secondary) were fitted along the length of the primary and lateral roots. The phenotypic plasticity space was created from the 20-point model of the NPK matrix datasets described above. For fresh weight, after 14 days of growth, we harvested and weighed 2 sets of 5 plants per plate in a weighing boat and measured their fresh weights using an analytical balance (Mettler Toledo XS64). We replicated these experiments in 3 experimental batches, which were separate from dry weight experiments. Confirmation of *col4-2, hb7-1*, and *bzip11-1* mutants is shown in **Extended Data Figs. 22-24**.

### ^15^N Measurements

In an independent experiment, *Arabidopsis* seeds were sown on agar plates containing one of 18 NPK treatments, consisting of nine N doses (0.1-80mM) combined with low pk or high PK conditions (**Fig. 2**). We completed two separate experiments, wherein each NPK treatment was labeled with 1% **^15^**N on either the nitrate or ammonium moieties of ammonium nitrate (one experiment contained NH_4_**^15^**NO_3_ and the other contained **^15^**NH_4_NO_3_). After 14 days of growth, ten Col-0 plants were individually harvested and dried in a tin cap and after drying, dry weight was measured using an analytical balance (Mettler Toledo XS64). The total N content and atomic percentage **^15^**N abundance of the samples were determined by continuous-flow mass spectrometry using a Euro-EA Eurovector elemental analyzer coupled with an IsoPrime mass spectrometer (GV Instruments).

### NPK Factorial Matrix RNA-seq Experiment

In an independent experiment, root and shoot tissue was harvested for RNA extraction from plants grown in a factorial matrix of 24 NPK dose conditions. This was a separate growth experiment from the plants for phenotype analyses in Figure 1. We excluded extreme N concentrations (0.1, 60, and 80mM) to avoid nutritional stress responses. Total RNA was extracted from shoots or roots using the RNeasy Plant Mini kit (Qiagen) following the manufacturer’s protocol. RNA quality was determined using a Bioanalyzer (Agilent Genomics). Total RNA from each sample was used to prepare an RNA-Seq library using a home-made protocol^80^. The RNA-Seq libraries were barcoded with the NEXTflex DNA Barcodes (Perkin Elmer). Twelve libraries were pooled and sequenced in one lane of the Illumina Hi-Seq platform with the paired-end 100-bp format at the Cold Spring Harbor Laboratory. Reads were then aligned to the *Arabidopsis* TAIR10 genome^81^ using Hisat2^82^, and gene counts called using FeatureCounts^83^ with Araport11 annotation^84^. Statistical analyses were then performed in R, as detailed below.

### NPK Transcriptome Analysis

After filtering out lowly expressed genes, ANOVA was completed on the top 1000 most variable genes using the Variance Partition analysis package in R^85^ (**Extended Data Fig. 25**). The same gene set was used as input into the DESEq2^34^ PCA function to visualize transcriptome clustering, which revealed strong transcriptome separation by N, P, and K treatments (**Extended Data Figs. 26 and 27**). This allowed us to relate gene expression variance to nutrient treatments, while showing the NPK treatment matrix has significant influence on transcriptome responses.

### Quantitative analysis to uncover NPK synergy response genes

We used the following DESeq2 formula to categorize gene expression changes in a full linear model, using a model simplification^86^:

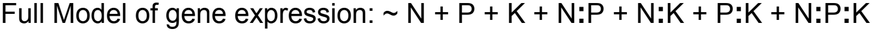

N in the model (N dose) was encoded as a continuous number in mM. The Likelihood Ratio Test (LRT) was used to compare the full model to a reduced model missing the term of interest. For example, the reduced model to identify N:P:K interaction-responsive genes would be ∼N + P + K + N:P + N:K + P:K. Higher order terms were removed from the full model when testing for a given ‘level’ of interaction (N:P:K was removed when testing for two-way interactions; the two way interaction terms and N:P:K were removed when testing for single term effects). This test determines if a significant amount of gene expression variance is caused by the difference between the full and reduced models, and the differences can be attributed to the removed term. After testing each term in the full model and filtering (False Discovery Rate, FDR<0.01), gene list intersections were completed to remove redundancy and give priority to the higher order interactions lists **(Extended Data Fig. 6)**. For example, if a gene was identified as N:K responsive, it was removed from the N and K responsive gene lists. Synergy response lists are therefore mutually exclusive from the other gene lists. Many genes were identified as P:K responsive. However, we did not focus on these genes as we were more interested in characterizing the influence of P and K on N dose responsive gene expression.

### NPK-Gene List Characterization and WGCNA Gene-To-Trait Analysis

NPK DEG lists were used as input for gene ontology analysis using the Panther^87^ gene ontology search tool in TAIR.org, and clusterProfiler^88^. Significantly enriched terms were further screened using FDR corrections on p-values. Lastly, reported Gene ontology terms were prioritized by selected NPK category/Tissue-specific gene ontology terms. Gene expression clustering was completed using the DEGpatterns function from DEGReport^89^. Entire transcriptome count datasets (not NPK-DEG filtered) were used to generate WGCNA^41^ co-expression networks in roots and shoots separately. Co-expression (unsigned) networks were built with individual transcriptome replicates using the blockwiseModules function in WGCNA^41^, which is designed for larger networks. Soft threshold powers (β) were identified using the soft-thresholding power function from WGCNA^41^. Co-expression adjacency values were weighted by β, which was equal to 6 for root, and 8 for shoot. ModuleMerge height was set to 0.25 and modules were required to contain at least 100 genes to reduce the number of network modules. Module eigengenes were then correlated to averaged trait outcomes from plants in the corresponding NPK matrix conditions (Gene-To-Trait). Modules were also intersected with NPK DESeq2 gene lists, with the background representing all expressed genes in either roots or shoots (Nutrient-to-Gene), either in VirtualPlant^90^ or in R. Intersection enrichment represents hypergeometric test z-scores. Heatmaps were then re-ordered and plotted next to each other (Nutrient-to-Gene-to-Trait Network, Fig. 4A). The list of Arabidopsis Transcription Factors (TFs) was obtained from atTFDB (AGRIS)^91,92^. DAP-seq DNA Binding profiles for hub TFs^43^ were obtained by uploading S4 and S9 module gene lists to the ConnecTF database^44^, and plotted using geom_segment in ggplot2^93^. Differential gene ontology enrichment for S4 and S9 was completed by first detecting photosynthesis and defense GO term enrichment in S9 and S4, respectively. Enrichment of genes from the associated GO Term IDs (see Fig. 4 legend) was tested in every shoot module using hypergeometric tests, and the resulting Z-score was plotted against module eigengene correlations to leaf area **(Fig. 4C)**.

### COL4 RNA-seq Analysis

WT and *col4* mutant (SALK_092012)^94^ seedlings were grown in a reduced NPK matrix of the four PK conditions (see Figure 1A) with two N doses (0.5 or 40 mM N) for 14 days. RNA was isolated from root tissue using the RNEasy Plant Micro Kit following the manufacturer’s protocol. Lexogen QuantSeq 3’ mRNA FWD Library Prep Kit was used to generate transcriptome libraries that were sequenced for 75 cycles on an Illumina NextSeq 500. Data was analyzed following the suggested Lexogen 3’seq pipeline. Briefly, Unique Molecular Identifiers (UMIs) were trimmed from reads and moved to the fastq header using the umi2index script provided by Lexogen. Adapter trimming and low quality read removal was completed with fastp^95^. The filtered reads were aligned to the TAIR10 genome^81^ with Araport11 annotation^84^ using STAR2.7.6a^96^. PCR-Duplicated reads were collapsed using the collapse_UMI_bam script provided by Lexogen. The final count matrix was generated by featureCounts^83^ with Araport11 annotation.

COL4*P:K synergy DEGs were identified using the DESeq2 LRT test using the full model ∼ Genotype + N + Balance + Genotype:N + Genotype:Balance + N:Balance + P + K + N:P + N:K. “Balance” was coded for P and K as balance (pk and PK), or imbalance (pK, Pk). Few genes were identified when testing for N-dose effects (reduced model with genotype:N removed, p.adj < 0.01). 75 DEGs were identified when testing for COL4 DEGs that depend on P:K synergy (reduced model with genotype:balance removed, p.adj < 0.01, **Fig. 5)**. Gene ontology enrichment tests were performed on the 75 COL4 P:K synergy DEGs using clusterProfiler^88^. A network was generated for these DEGs using Log2FC data from DESeq2, and plotted in Cytoscape^97^. An independent WGCNA^41^ network was generated to correlate COL4 root transcriptome experiment counts **(Extended Data Fig. 20)**, to WT and *col4-2* root growth in the NPK matrix **(Extended Data Fig. 18B)**, following WGCNA^41^ methods described above.

## Author Contributions

A.P, G.K, and G.M.C conceptualized the project and designed the Arabidopsis NPK matrix. W.E.H, V.A, J.D, T.J, G.J.K, M.V.S, J.H., H-J.S, M.S, and S.R generated data. M.K, K.V and J.C guided data processing, analysis, storage, and management. W.E.H analyzed and visualized data. W.E.H and V.A wrote the manuscript. A.P, G.K, S.C.H, and G.M.C secured funding and all authors edited the manuscript.

## Data Availability

Raw reads and gene expression counts from the NPK matrix transcriptome dataset, and from the *col4* mutant transcriptome dataset, will be made available immediately upon publication, and are available in **Supplementary Tables 6 and 7**.

## Acknowledgements

We thank John Wiley & Sons for permission to reproduce Figure 3 from Murashige and Skoog, 1962 (License no. 3641560283855, **Extended Data Fig. 3**). This work was supported in part through the NYU IT High Performance Computing resources, services, and staff expertise. We thank NYU Gencore for their generous support and resources. We acknowledge Dr. Veronica Sondervan and Melissa de la Bastide for their help in transcriptome data management and storage.

## Extended Data

**Extended Data Figure 1:**
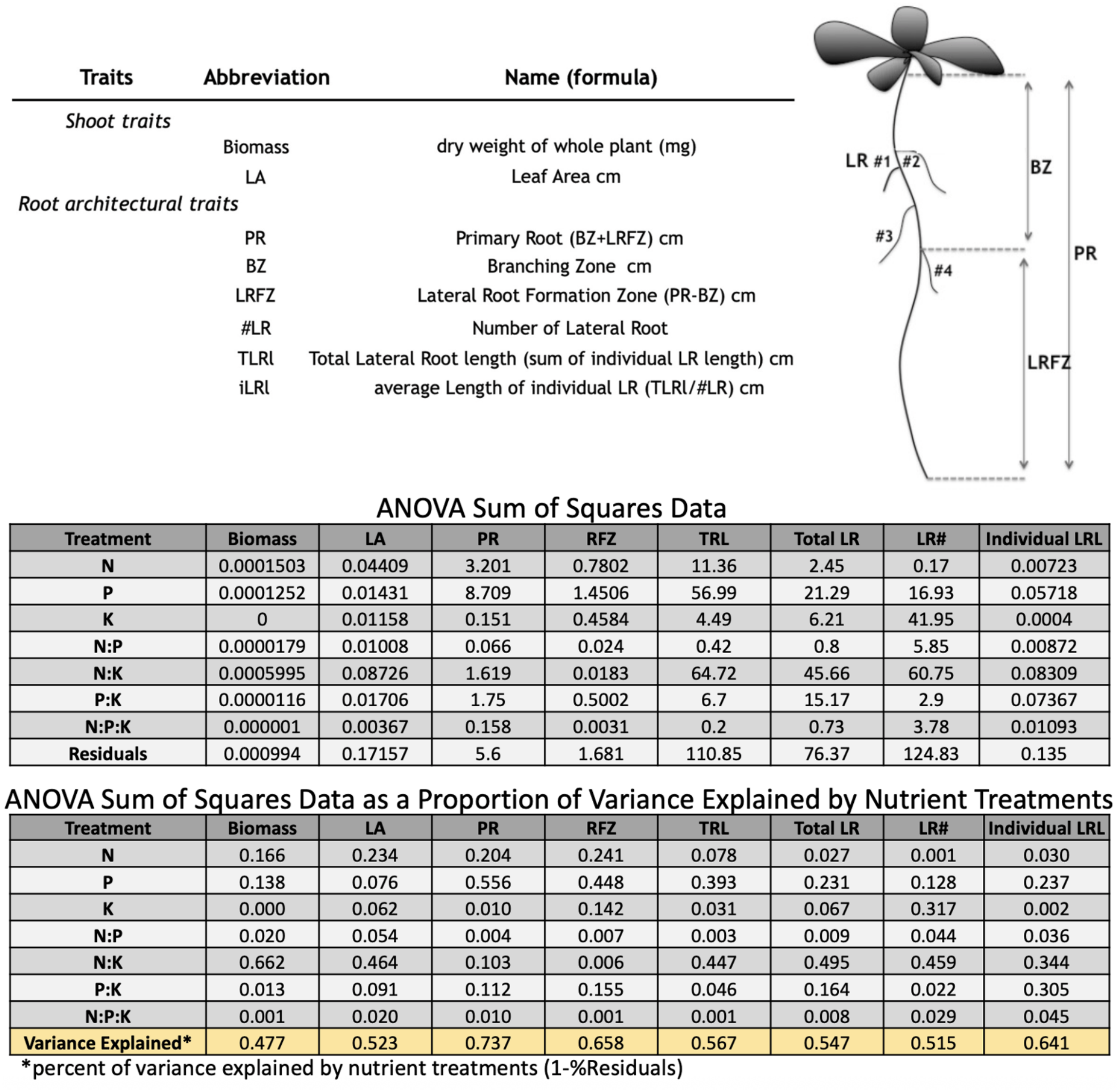
Arabidopsis displays organ-specific responses to the NPK treatment matrix. A schematic of the traits measured in the Arabidopsis NPK matrix are shown above tables describing ANOVA results from modeling N:P:K interactions for each trait.

**Extended Data Figure 2:**
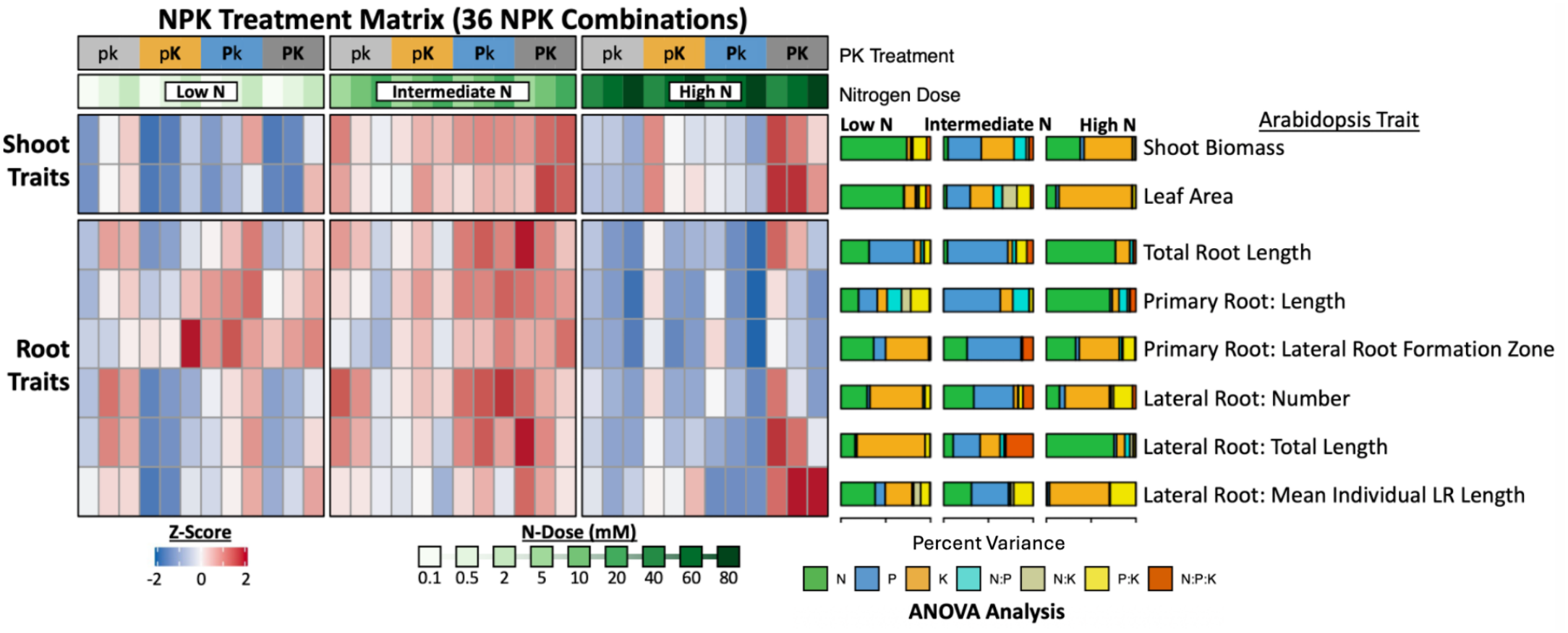
The effects of P and K on plant phenotypes depend on N dose. A heatmap is shown of the z-score scaled trait data, next to bar plots denoting N-state specific ANOVA data per trait.

**Extended Data Figure 3:**
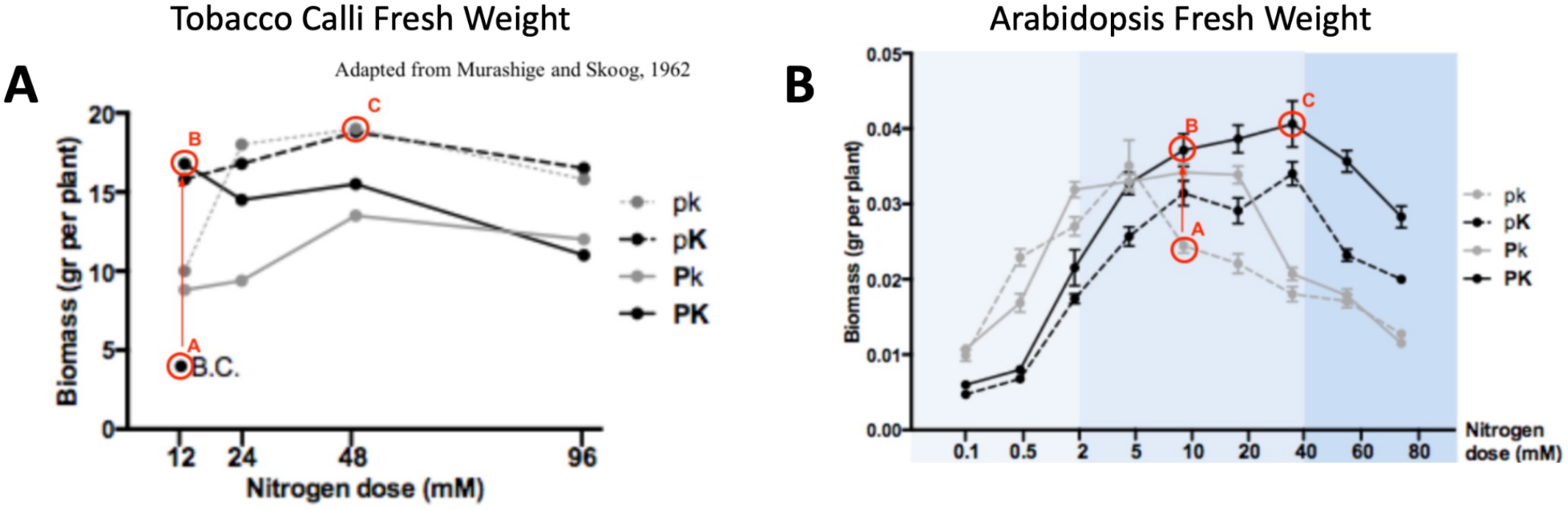
Growth responses to NPK vary between Arabidopsis and tobacco calli. A) Re-plotting of the original Murashige and Skoog tobacco callus biomass dataset, shown next to our Arabidopsis fresh weight dataset (B). A, B, and C circles represent points of similarity between the datasets. Reproduced from Murashige T, Skoog F, 1962: A revised medium for rapid growth and bio assays with tobacco tissue cultures. *Physiologia Plantarum* 15: 473–497, Figure 3, with permission from John Wiley & Sons. © 1962 Scandinavian Society for Plant Physiology.

**Extended Data Figure 4:**
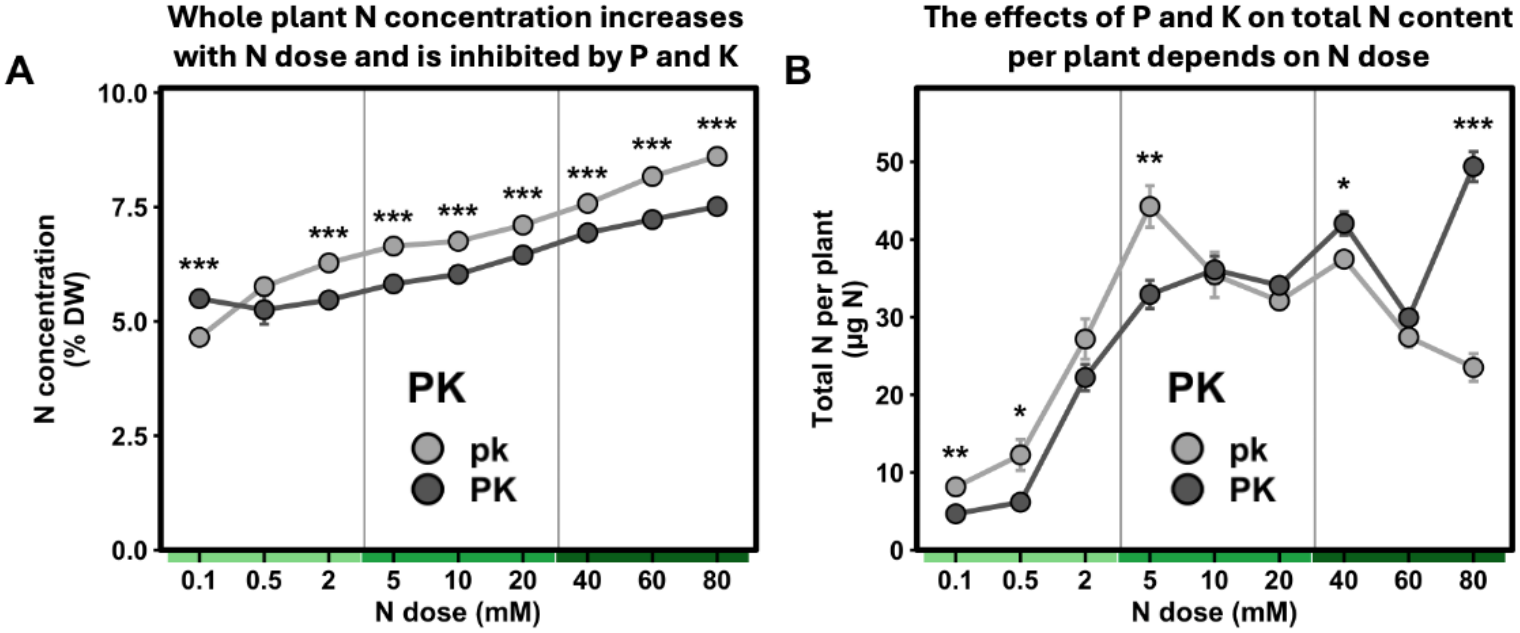
N concentration increases with N dose, but is inhibited by PK. A) The concentration of N in 14 day old seedlings (dry weight) increases with N dose, but is inhibited by increasing P and K. B) Total N per plant depends on PK levels. Plants in high P/high K have more total N, but are large enough to dilute this nitrogen, leading to lower overall N concentrations.

**Extended Data Figure 5:**
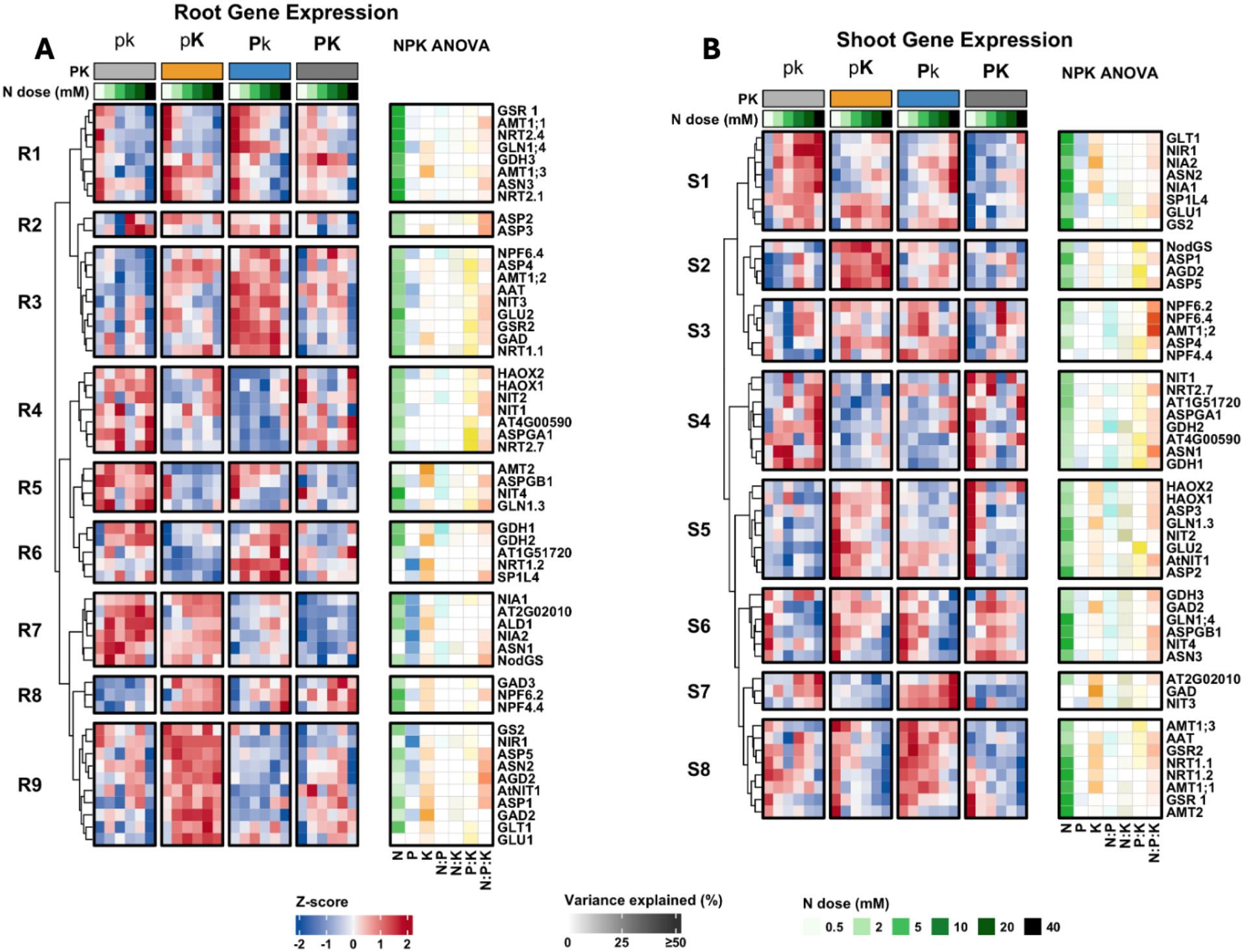
Canonical N metabolism genes incorporate P and K signals. The Z-score scaled gene expression of N metabolism genes from the KEGG database^33^ are plotted across the NPK matrix gene expression dataset in roots (A) and shoots (B). The percent of variance explained by NPK-related ANOVA terms are shown in heatmaps.

**Extended Data Figure 6:**
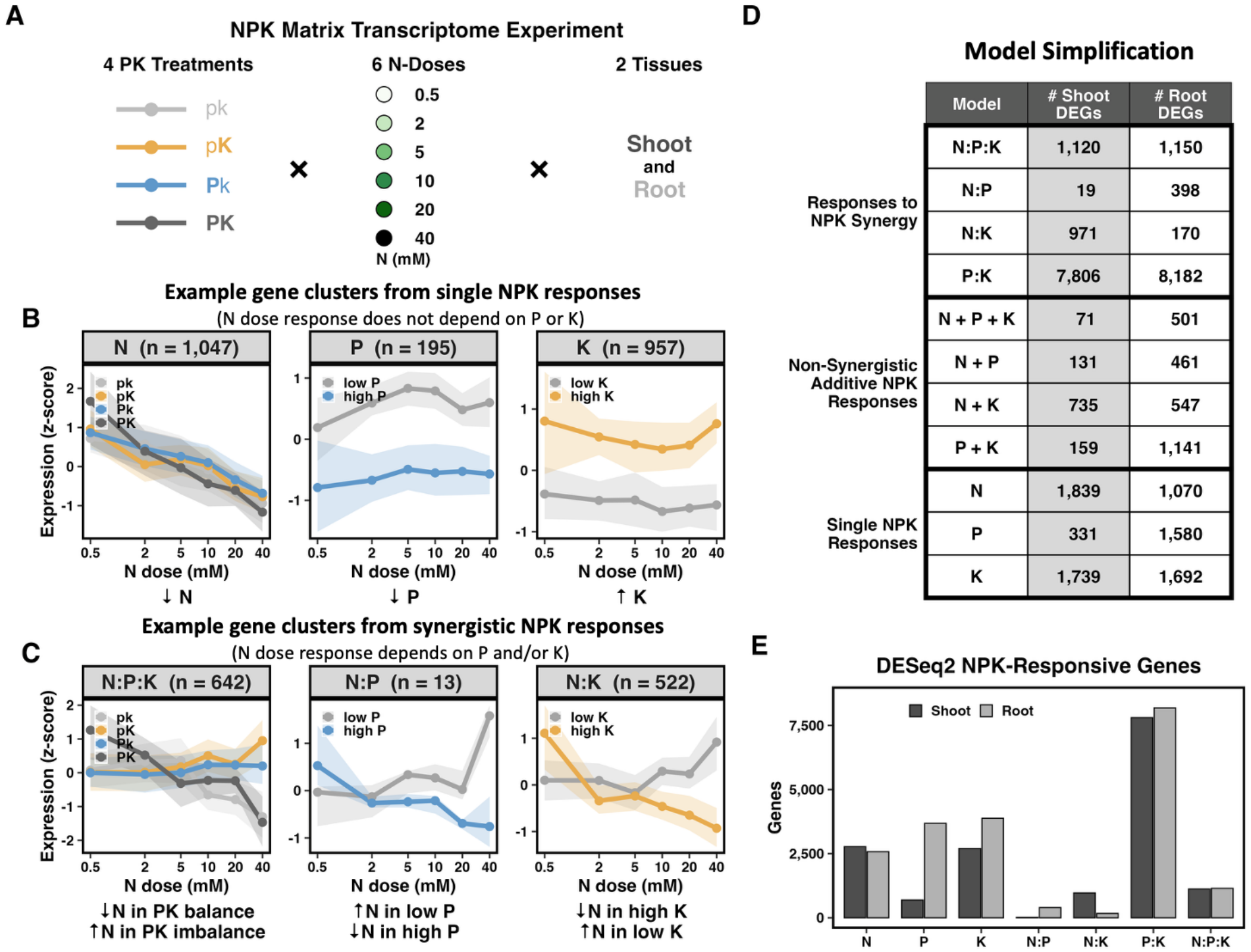
A model simplification uncovers single, additive, and synergistic NPK transcriptome responses. **A)** NPK matrix conditions used in mRNA seq of Arabidopsis roots and shoots. Examples of non-synergistic (B) and synergistic (C) NPK gene expression responses. D) Number of genes by model category. E) Bar plot of gene list size in both tissues.

**Extended Data Figure 7:**
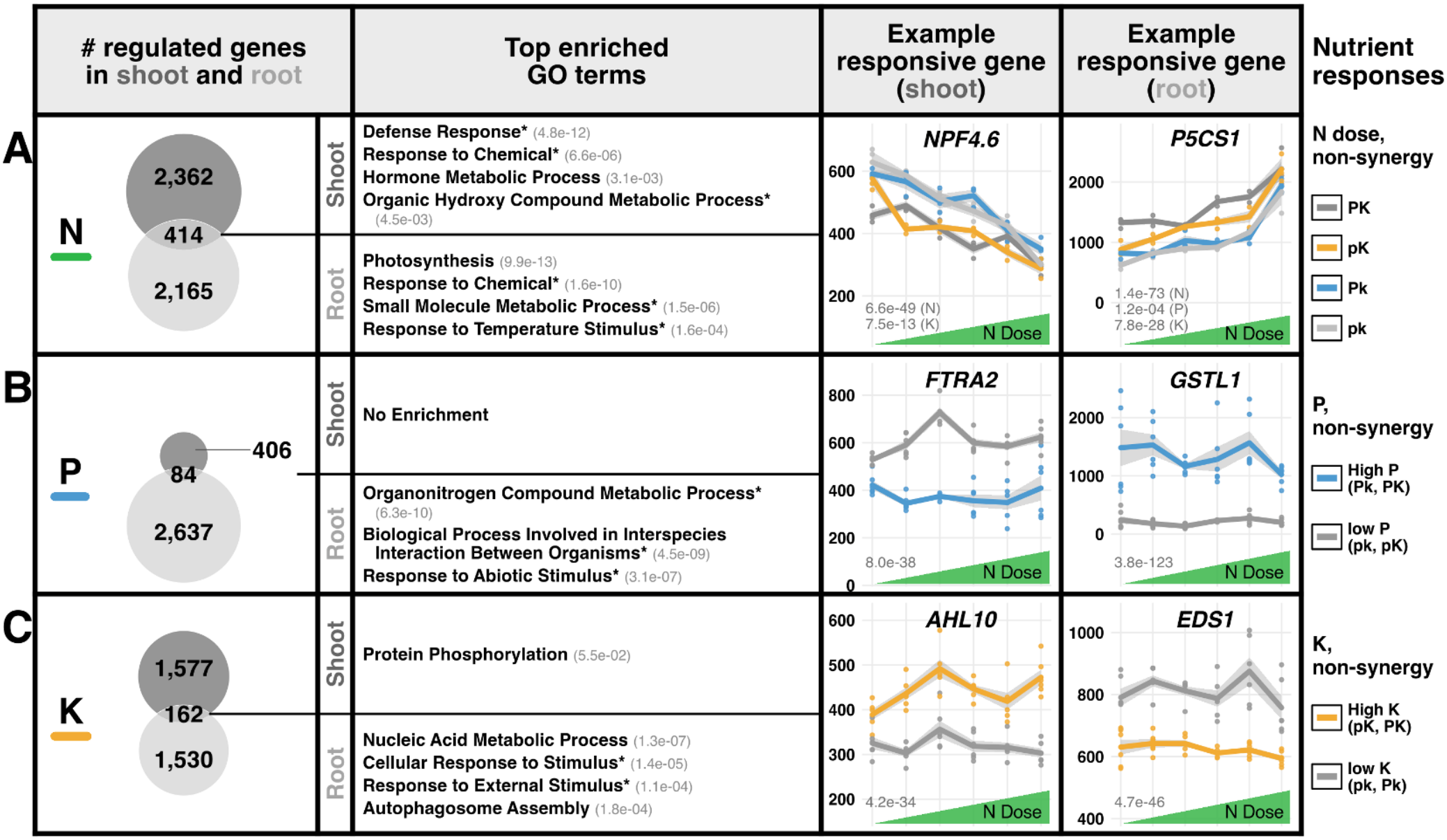
The *Arabidopsis* transcriptome responds to individual N, P, and K signals. Significant organ-specific gene expression responses to N dose and P, or K signals (**A/B/C**) are shown along with example gene expression profiles in both shoots and roots, and significantly enriched GO terms. This is a list of all N dose response genes (A), wherein the list of N dose response genes in Figure 3A represents N-dose exclusive genes that don’t incorporate any additive signals from P and K.

**Extended Data Figure 8:**
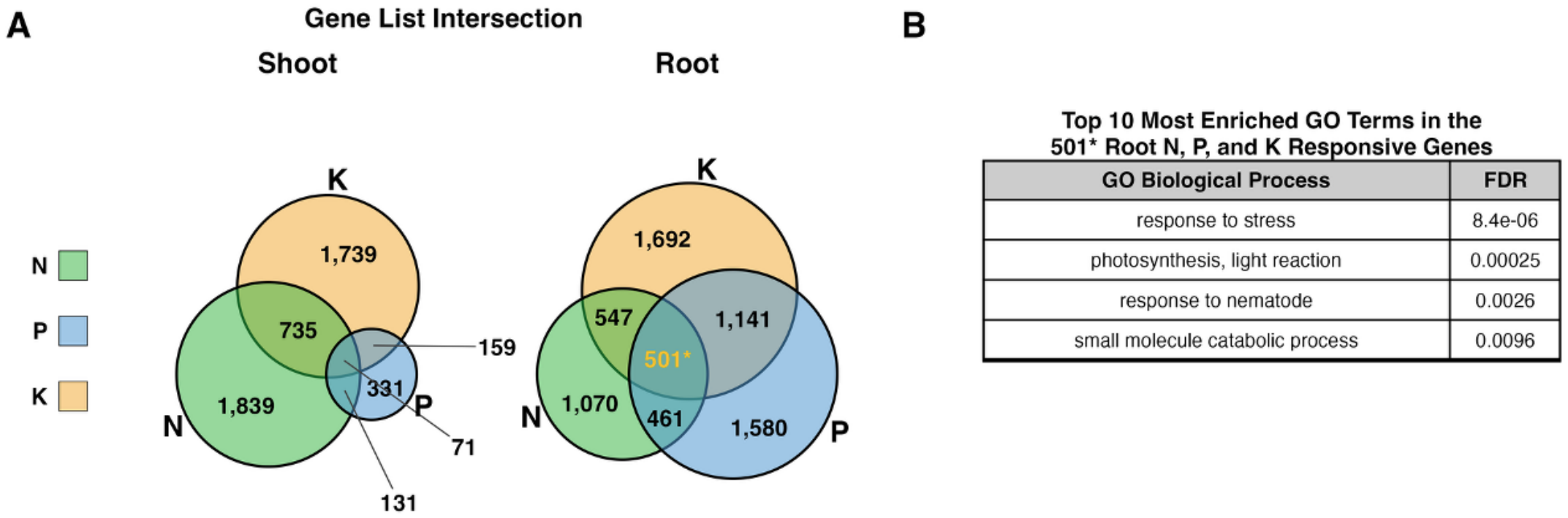
Root genes that respond to N, P, and K are enriched for stress and photosynthesis genes. **A)** Gene list intersections reveal 501 genes in root that respond to N, P, and K (N&P&K). **B)** The top 10 most enriched GO terms among the 439 N&P&K genes in root are shown.

**Extended Data Figure 9:**
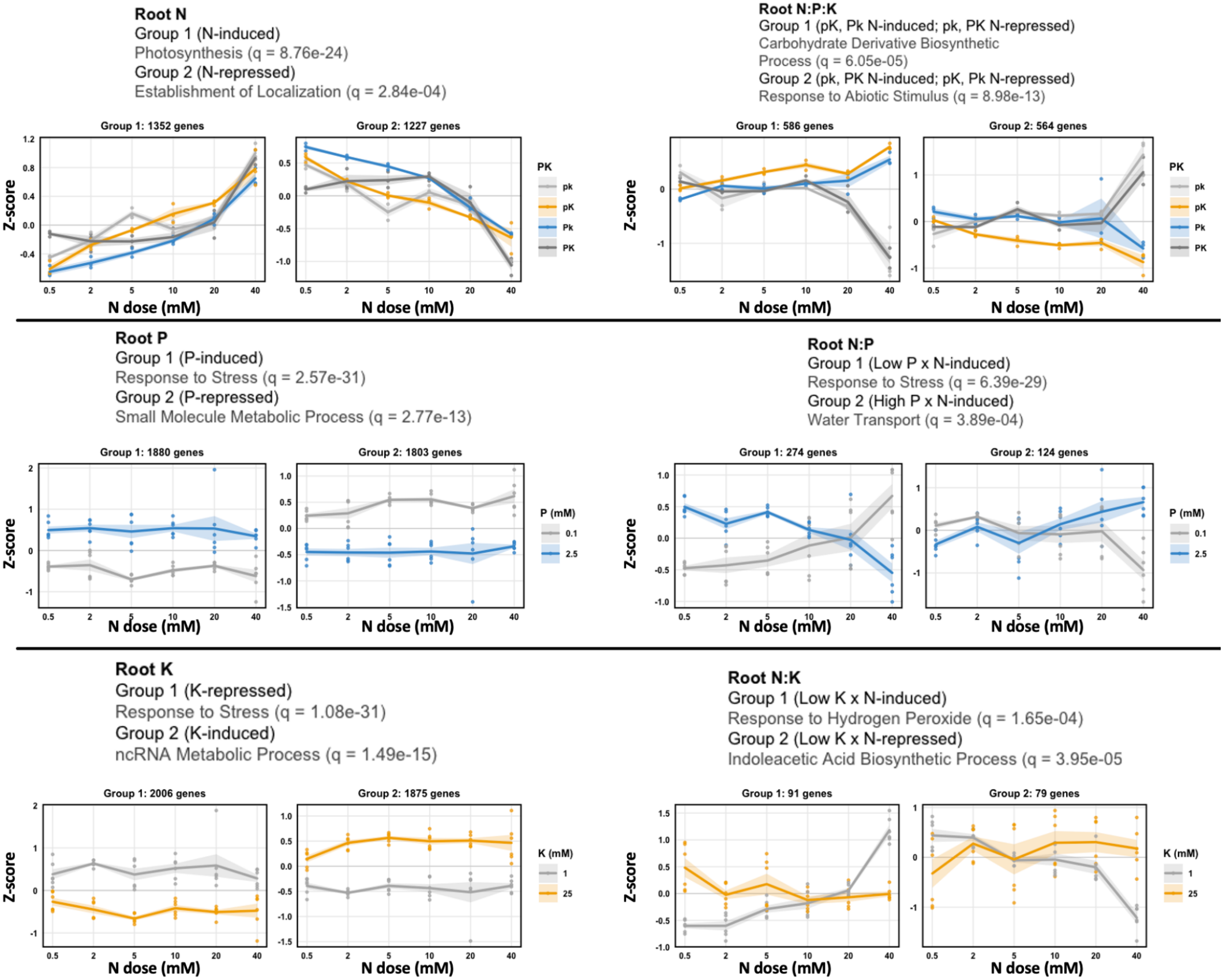
Clustering and GO term enrichment of root NPK response genes. Root DEGs were binned into clusters by NPK response category and separated into “induced” or “repressed” and subjected to gene ontology enrichment analysis.

**Extended Data Figure 10:**
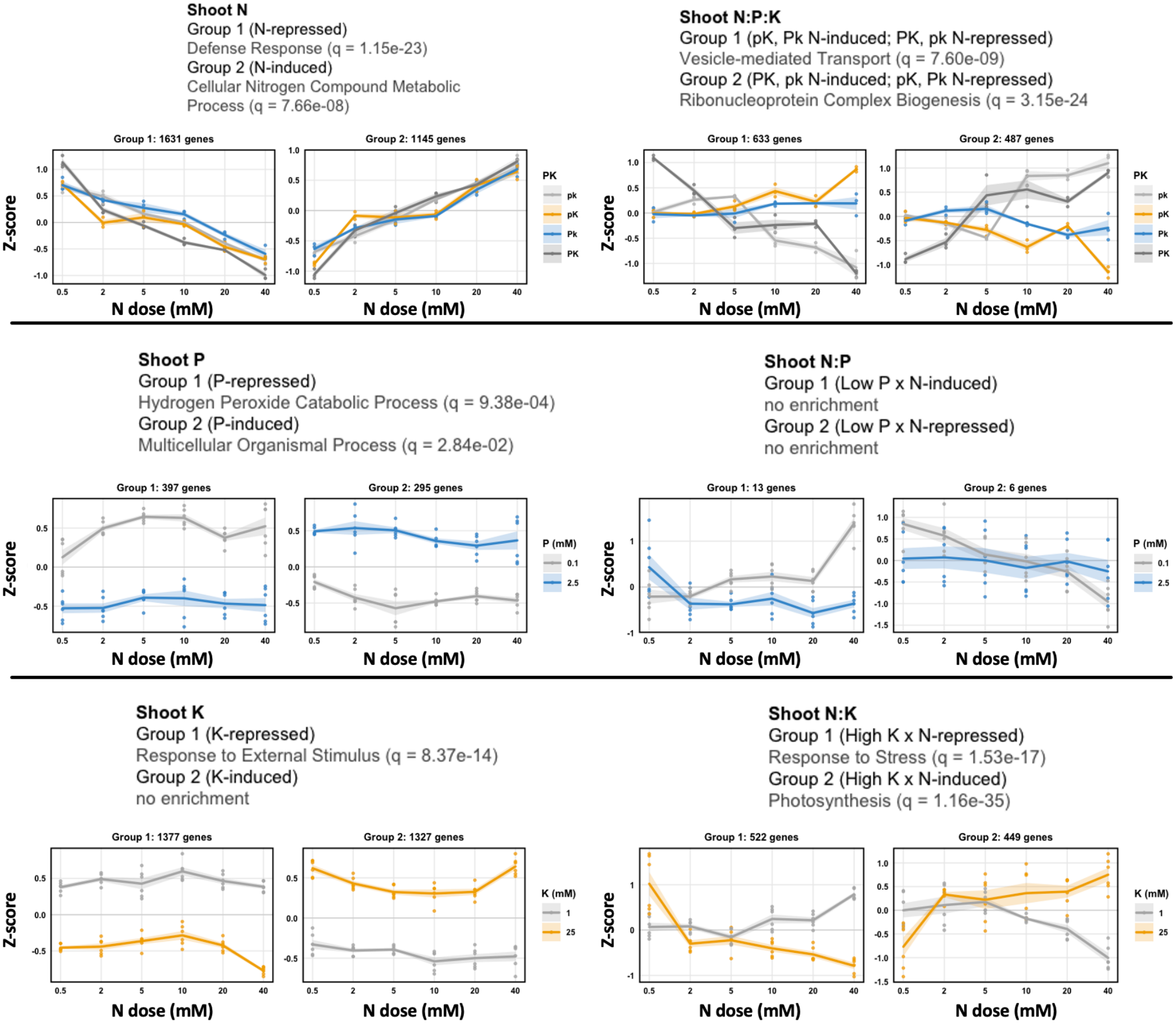
Clustering and GO term enrichment of shoot NPK response genes. Shoot DEGs were binned into clusters by NPK response category and separated into “induced” or “repressed” and subjected to gene ontology enrichment analysis.

**Extended Data Figure 11:**
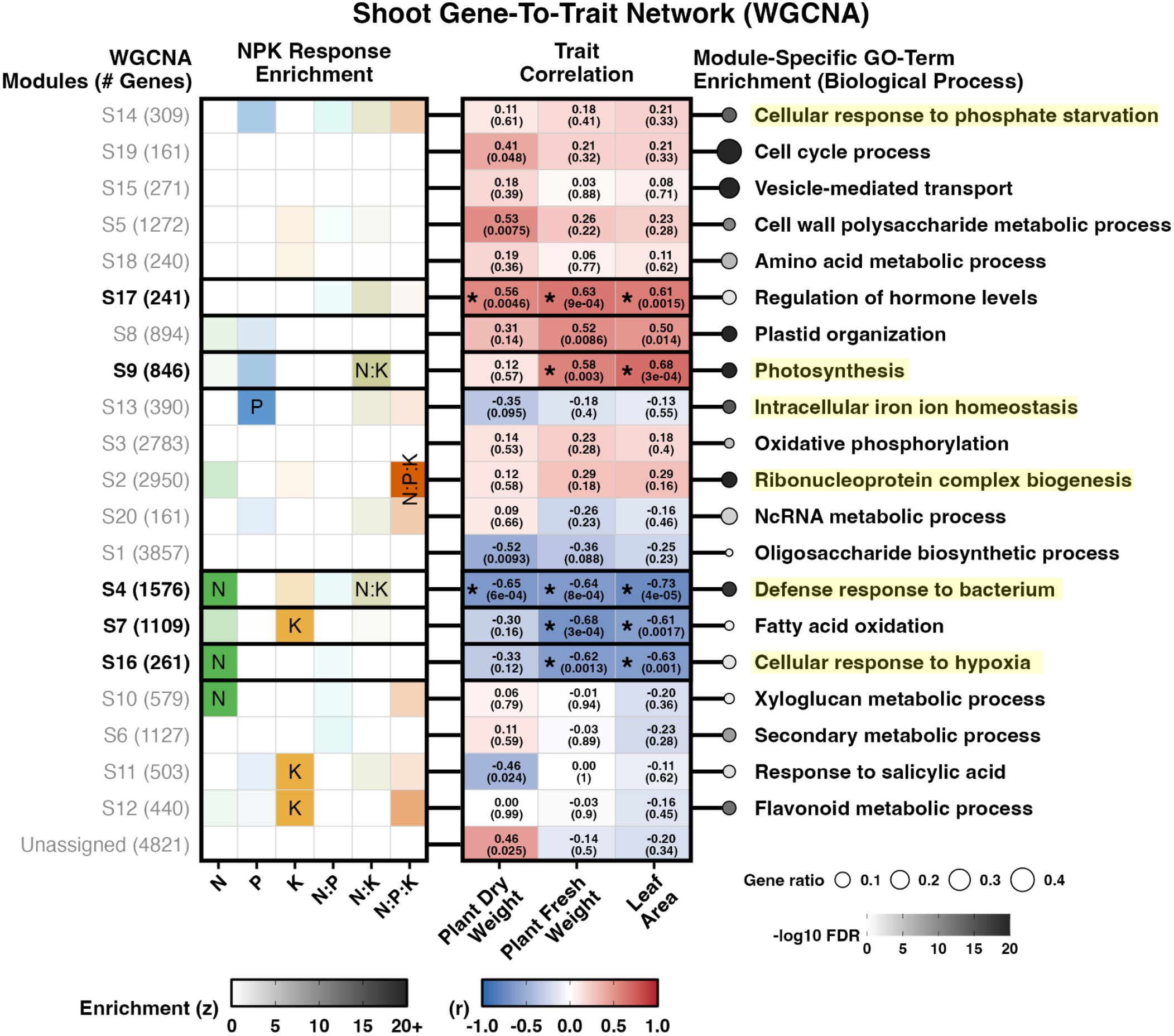
NPK shoot network modules are correlated to shoot growth in the NPK matrix. **A)** Shoot WGCNA gene-to-trait network modules, in conjunction with module-specific NPK gene set enrichment. The number of genes per module is shown in parenthesis. Module specific trait-correlations from WGCNA are shown. **B)** The most significant GO term enriched in each module is shown.

**Extended Data Figure 12:**
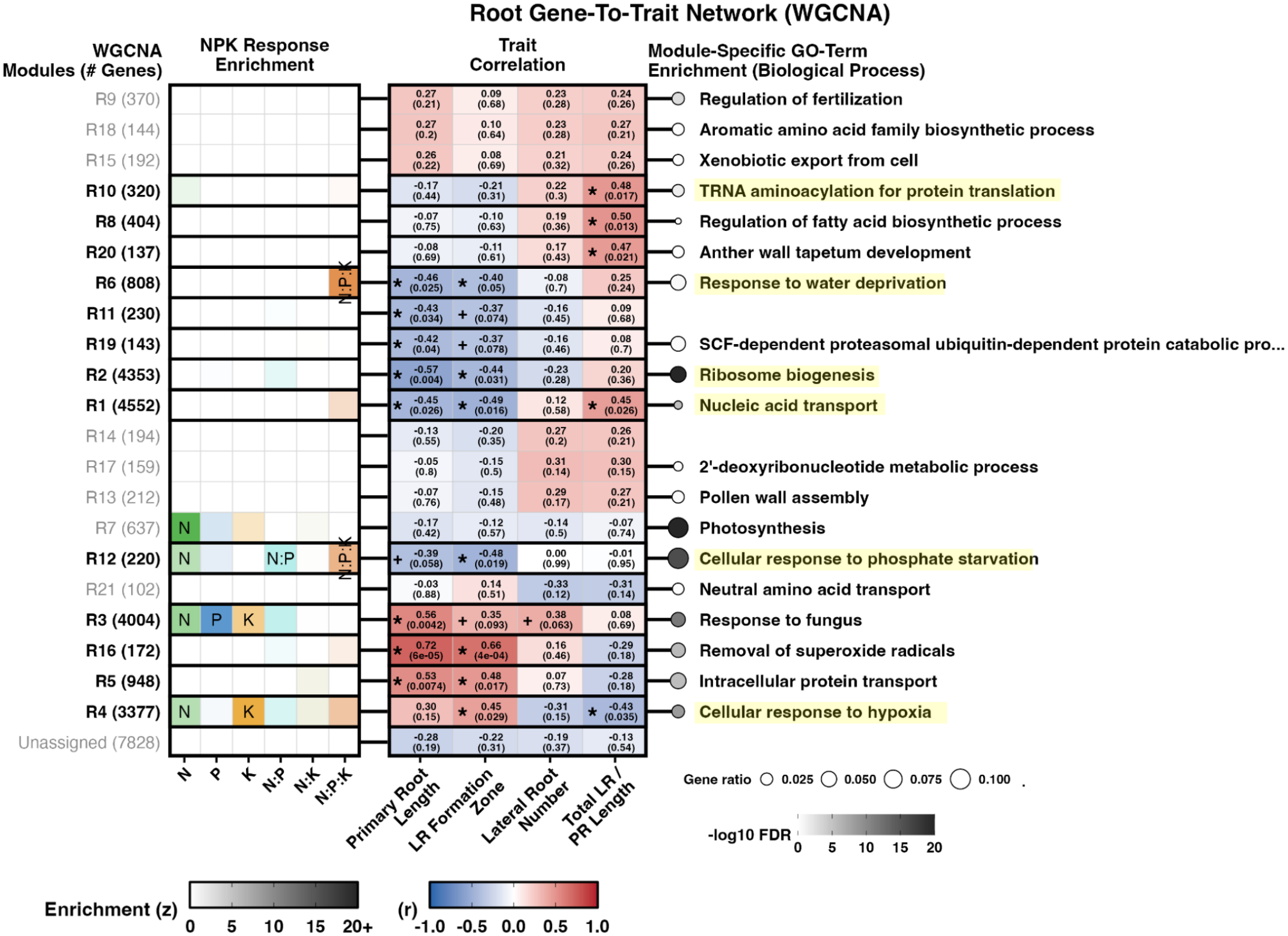
NPK root network modules are correlated to root growth in the NPK matrix. **A)** Root WGCNA gene-to-trait network modules, in conjunction with module-specific NPK gene set enrichment. The number of genes per module is shown in parenthesis. Module specific trait-correlations from WGCNA are shown. **B)** The most significant GO term enriched in each module is shown.

**Extended Data Figure 13:**
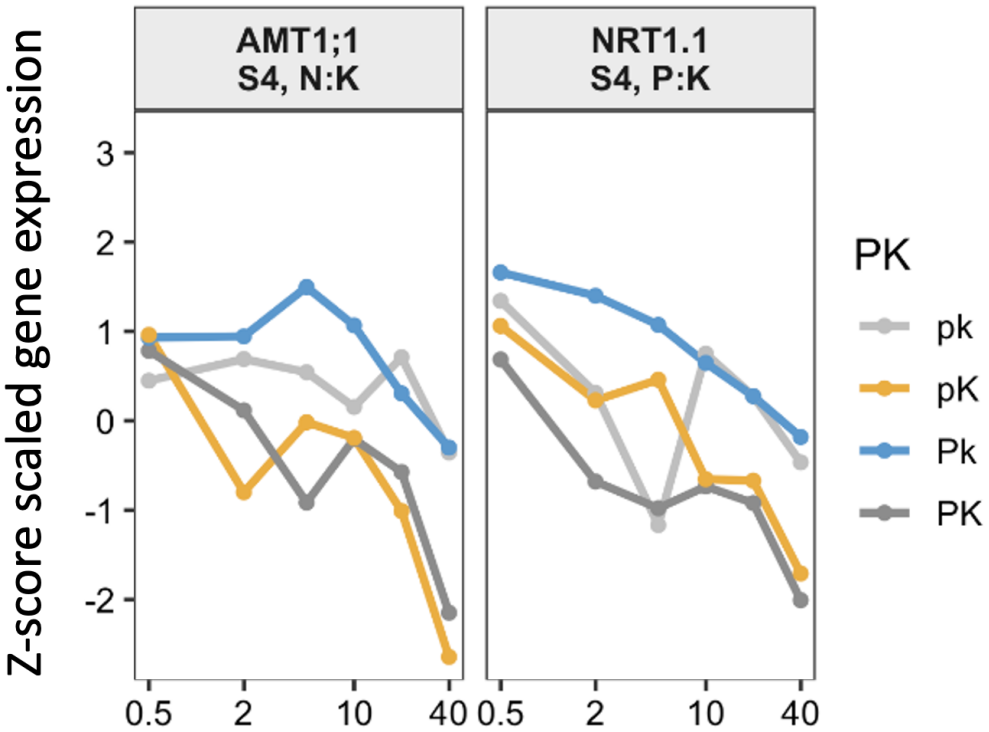
Gene expression of *AMT1;1* and *NRT1.1* is repressed by N & K. Z-score scaled gene expression (DESeq2 normalized counts) of either *AMT1;1* (AT4G13510) or *NRT1.1* (AT1G12110) is shown across N doses and PK conditions.

**Extended Data Figure 14:**
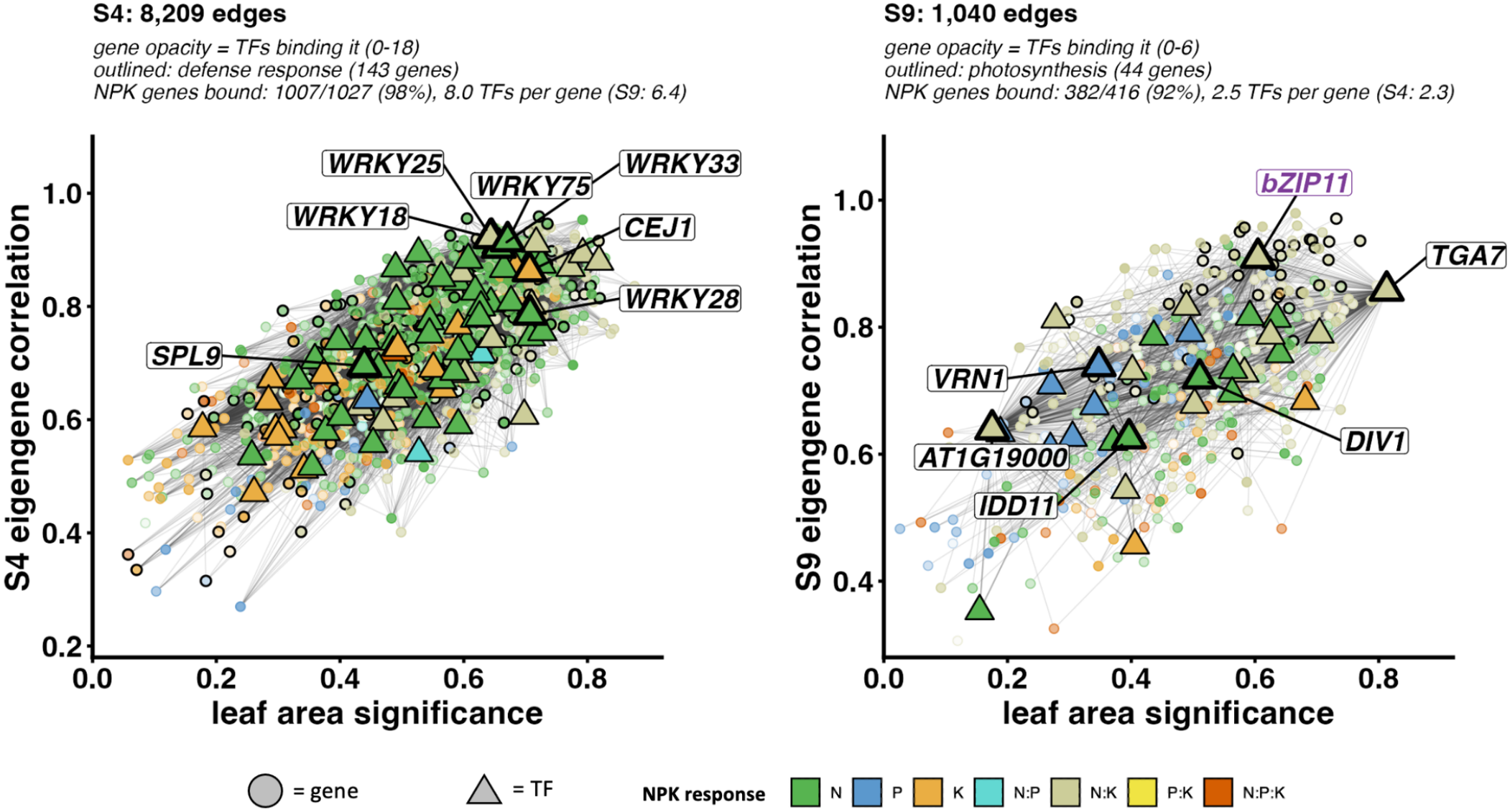
Hub TFs based on DAP-seq binding out-degree in S4 and S9. For S4 (left)and S9 (right), the module eigengene correlation per gene is plotted against the gene significance for Leaf Area. Nodes are colored by NPK response, and circular nodes with black borders mark photosynthesis genes (GO:0015979) or defense genes (GO:0006952). DAP-seq edges for 6 TFs are overlaid onto the network to denote module TFs binding within 500 BP of the promoter of a module target gene. TFs are shown as large triangles. Gene opacity denotes in-degree, so as genes become darker, they are bound by more S9 TFs. Top 6 TFs based on DAP out-degree are shown, in S9 this is all TFs with DAP-seq.

**Extended Data Figure 15:**
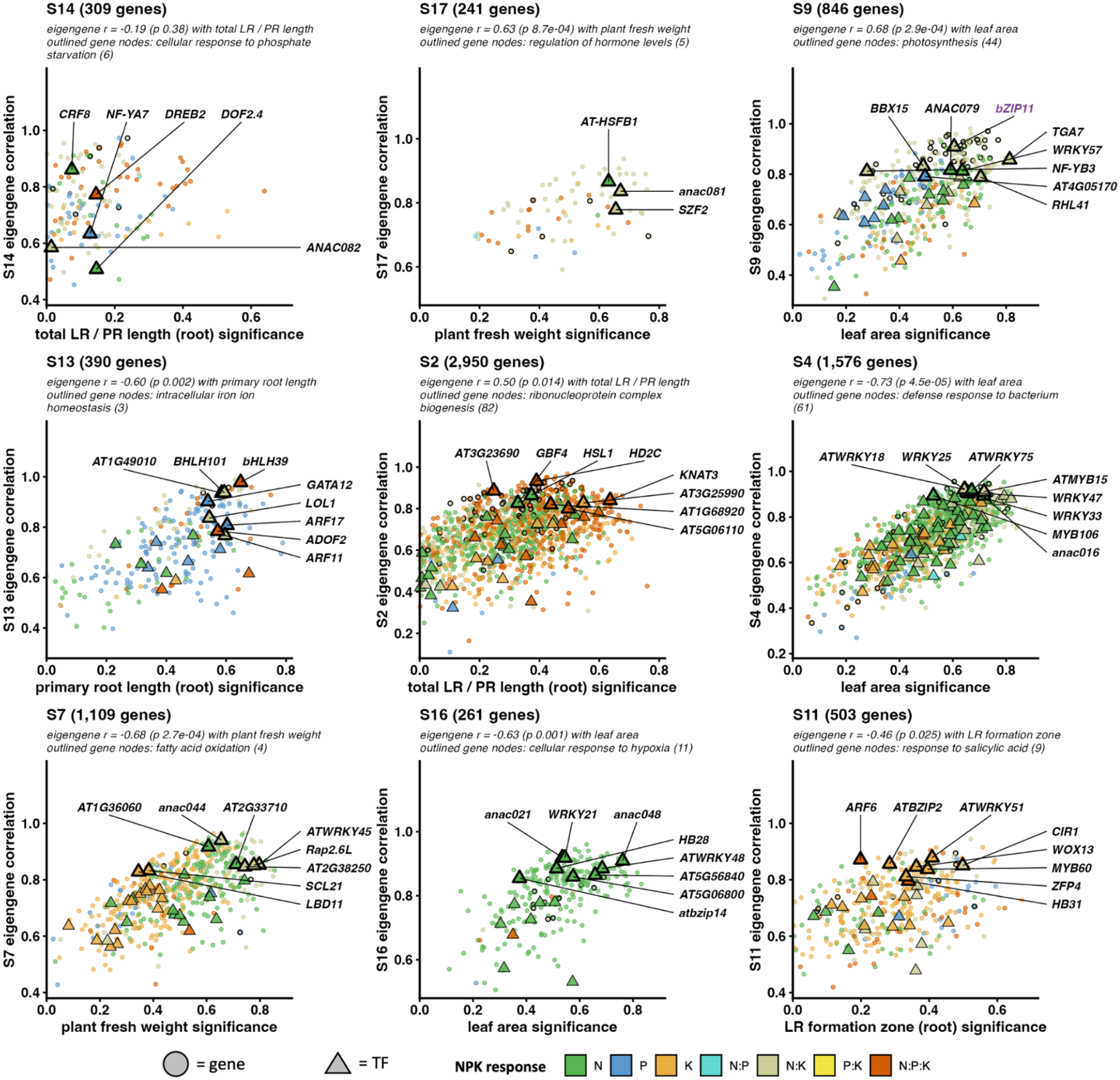
Shoot Hub TFs based on TF gene expression per trait-correlated module. Module eigengene correlations per gene are plotted against the gene significance for the most significantly correlated trait per module. Nodes are colored by NPK response, and circular nodes with black borders mark genes associated with the most enriched GO term per module. TFs are shown as large triangles.

**Extended Data Figure 16:**
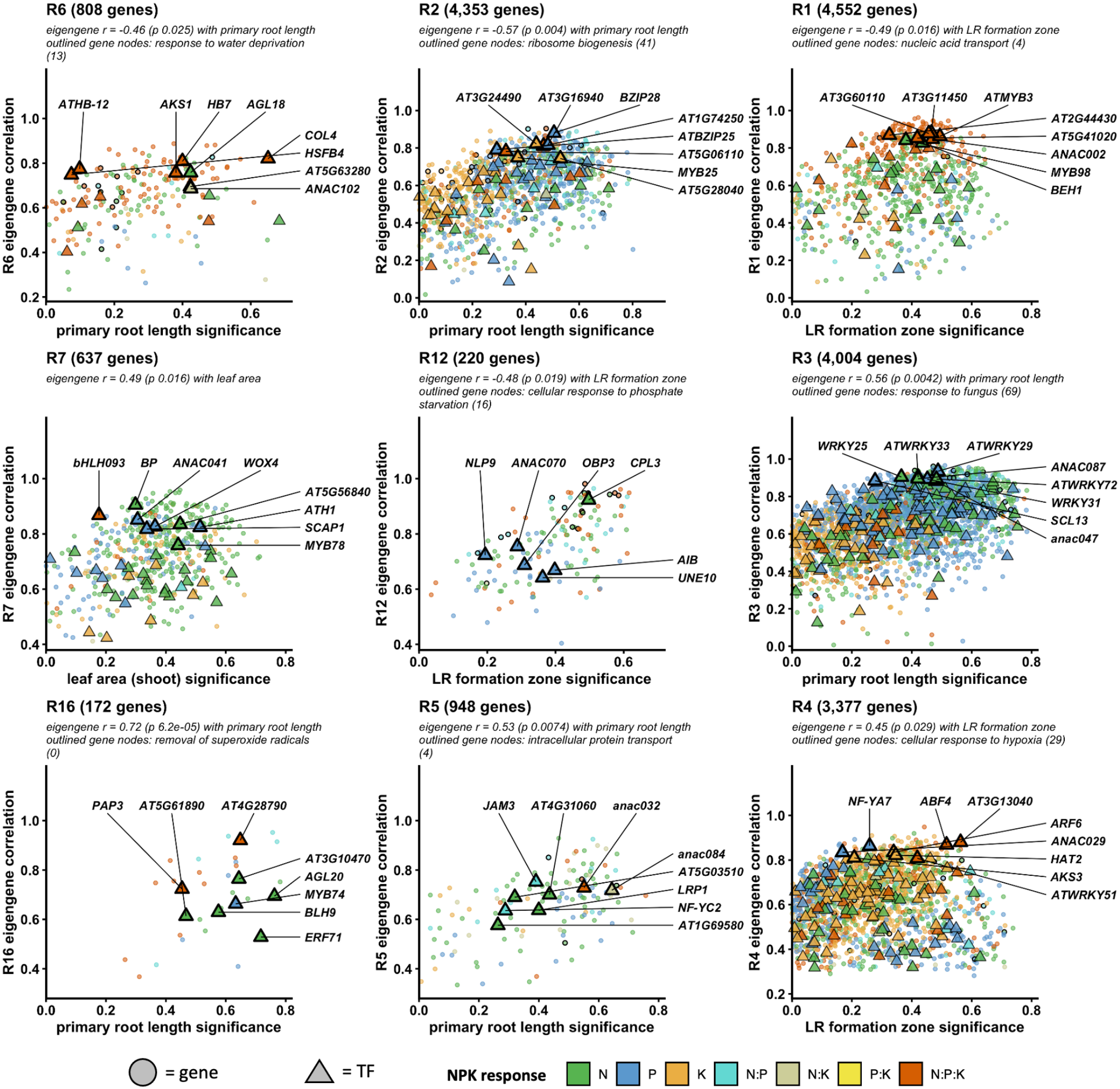
Root Hub TFs based on TF gene expression per trait-correlated module. Module eigengene correlations per gene are plotted against the gene significance for the most significantly correlated trait per module. Nodes are colored by NPK response, and circular nodes with black borders mark genes associated with the most enriched GO term per module. TFs are shown as large triangles.

**Extended Data Figure 17:**
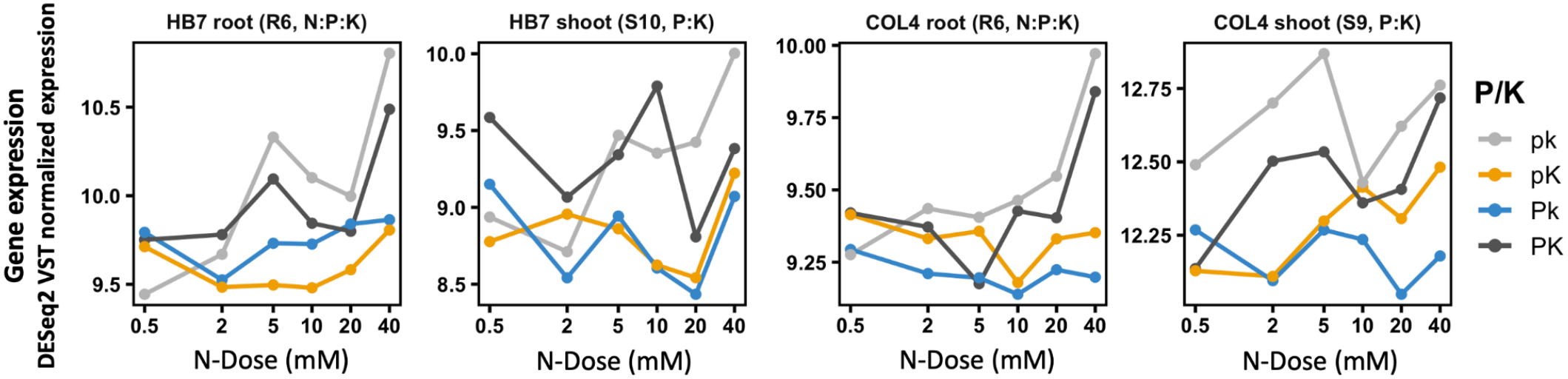
Gene expression of *HB7* and *COL4* is induced by N-dose when P and K are relatively balanced. Gene expression (DESeq2 normalized counts) of either *HB7* (AT2G46680) or *COL4* (AT5G24930) is shown across N doses and PK conditions.

**Extended Data Figure 18:**
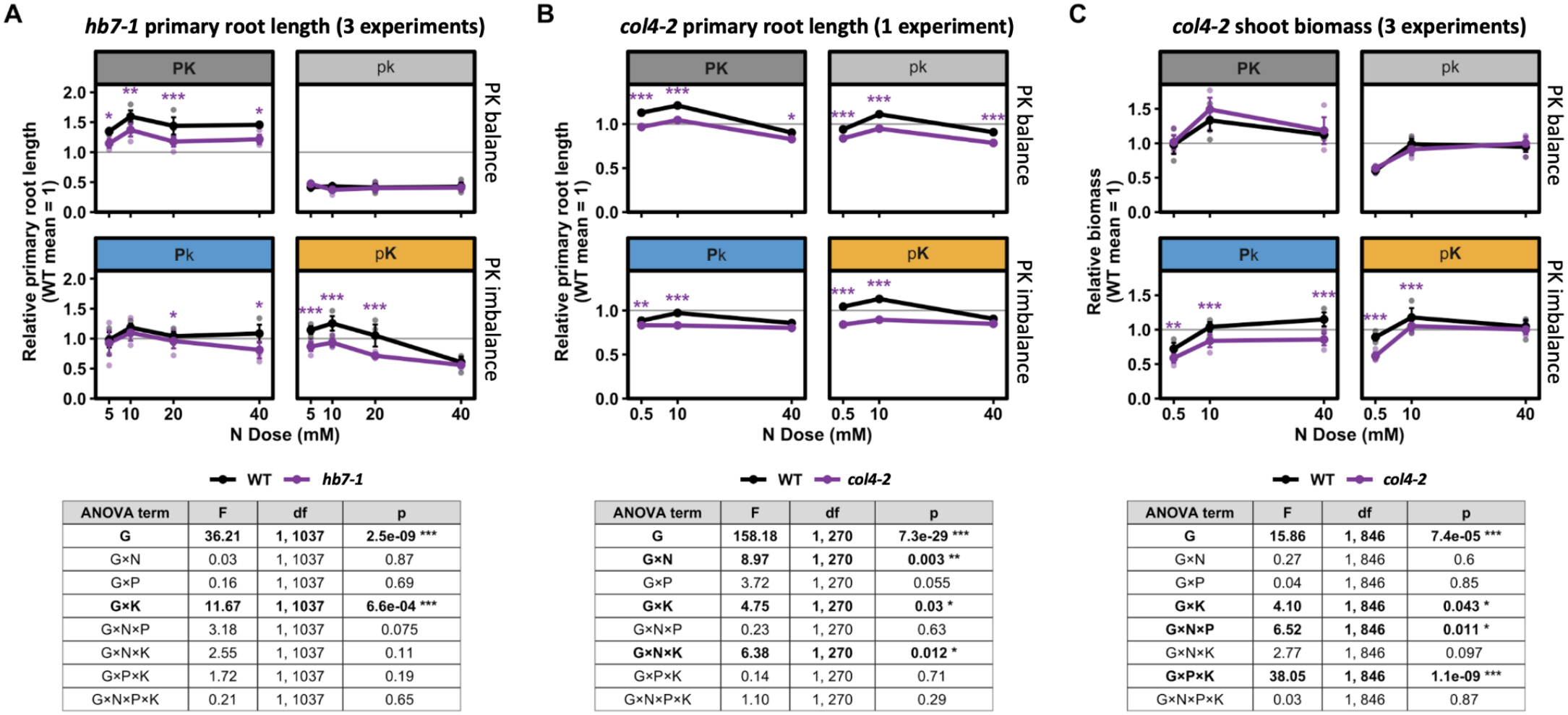
NPK matrix mutant phenotypes for hb7-1 and col4-2 mutants. T-DNA mutants (hb7-1 or col4-2) or WT Col-0 plants were grown across reduced NPK matrices. The number of biological replicates per phenotype is shown, representing 9-12 plants per genotype, per condition. Data are shown scaled to the mean value from WT per experiment, to allow for concomitant plotting. ANOVA stats were run across raw phenotype values, modeling trait ∼ Experiment + Genotype × N × P × K, with N coded as a continuous variable.

**Extended Data Figure 19:**
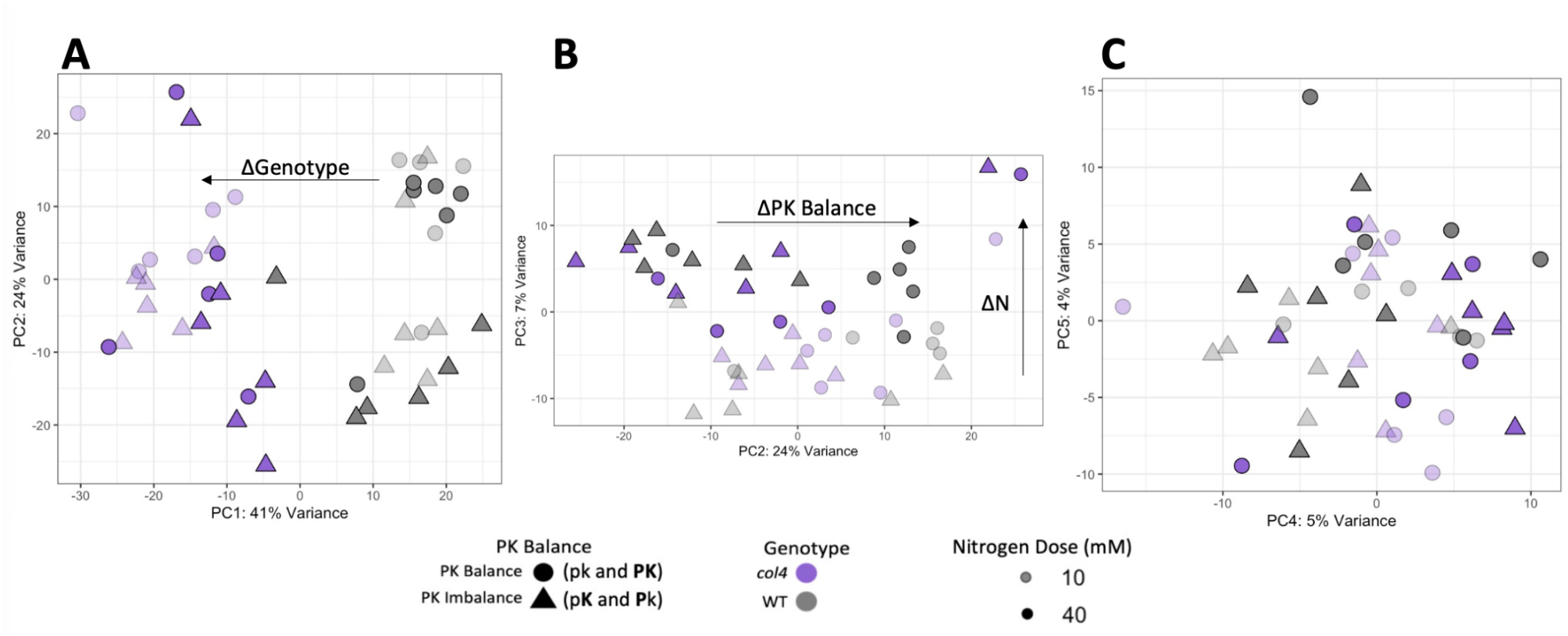
Mutating *COL4* reprograms the root transcriptome. Principal Component Analyses (**A/B/C**) representing the effects of *COL4* mutation, N dose, and PK treatments on root transcriptomes.

**Extended Data Figure 20:**
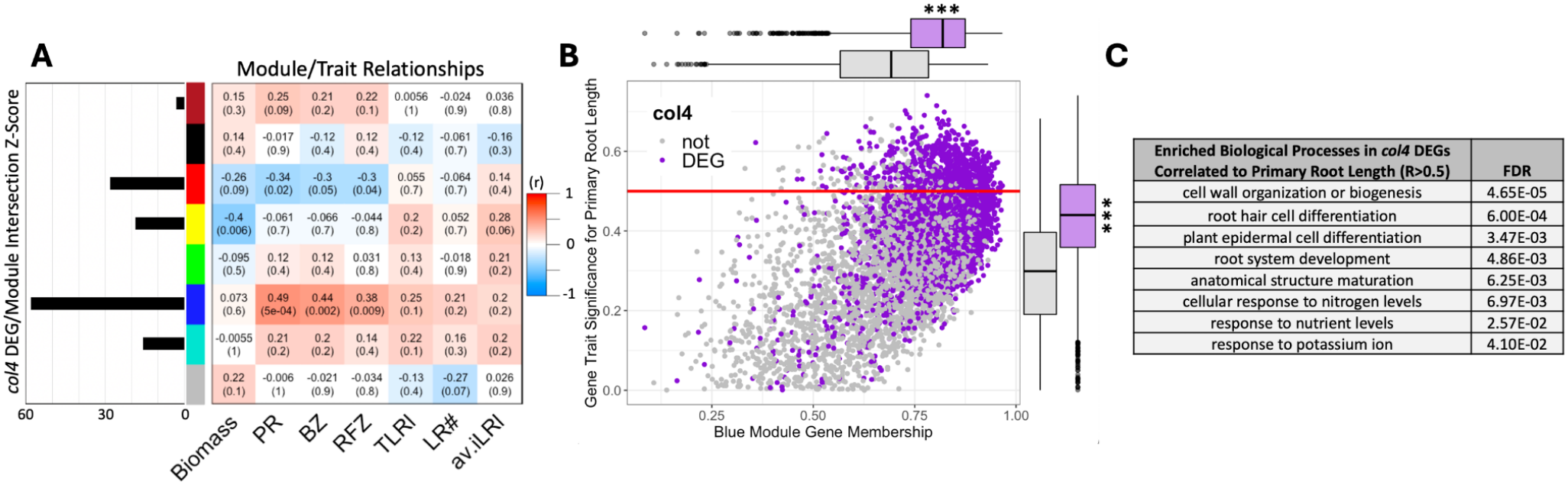
COL4 DEGs in roots are positively correlated to primary root length. A) WGCNA correlation network between the *col4-2*/WT root mutant transcriptome experiment, and the *col4-2*/WT primary root length experiment **(Extended Data** Fig. 18B). B) Correlation between each gene and the Blue Module eigengene, and each genes primary root length significance, where purple points are *col4-2* genotype DEGs, and grey points are non-*col4-2* genotype DEGs. T-Tests were run to test for differences between DEG categories. Top enriched GO terms among the *col4-2* DEGs in the Blue Module (purple points in part B) are shown.

**Extended Data Figure 21:**
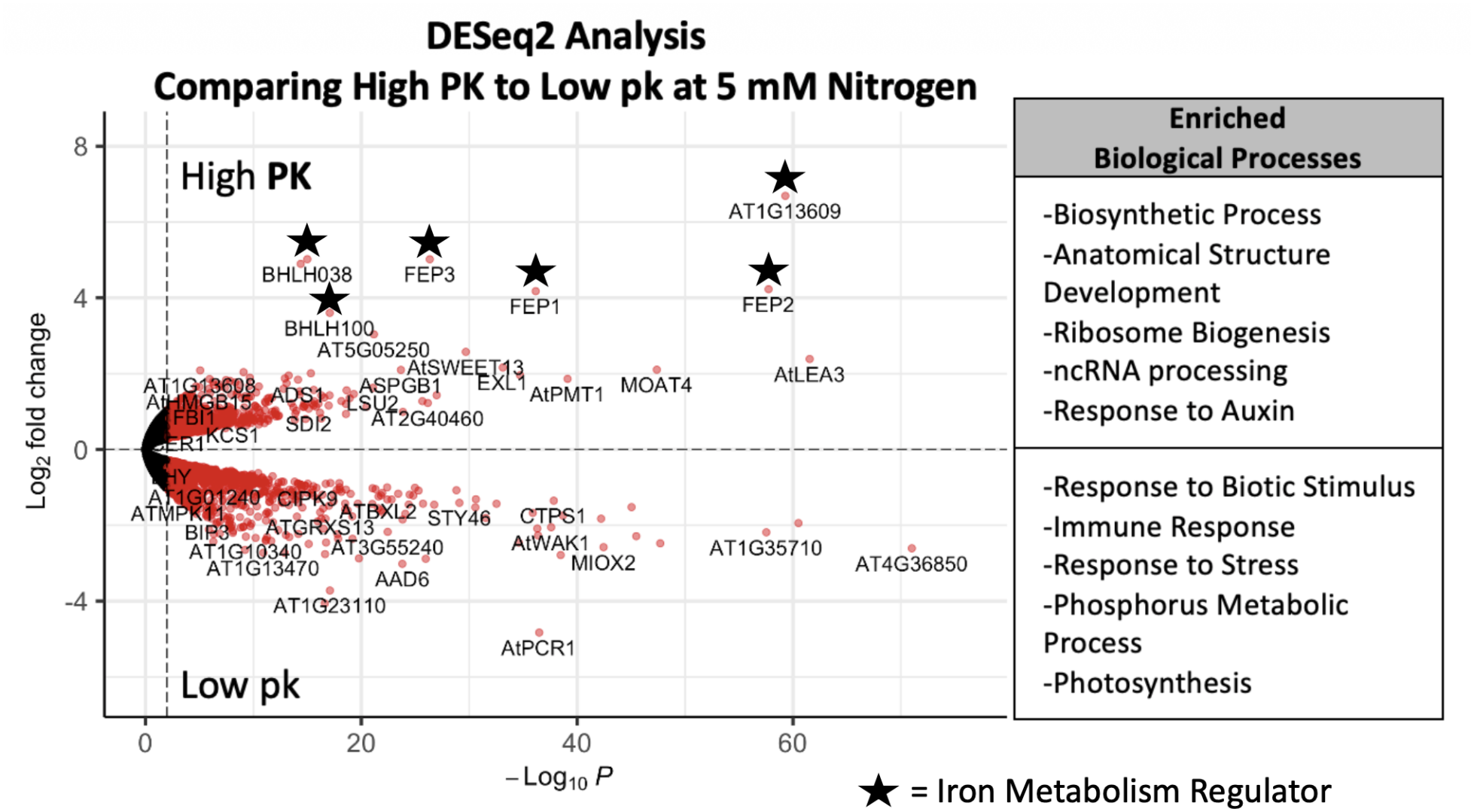
Iron related genes and TFs are upregulated in optimized NPK conditions. DEGs between low p/low k versus high P/high K reveal the genes most upregulated in the most optimal NPK condition for plant biomass are associated with iron metabolism.

**Extended Data Figure 22:**
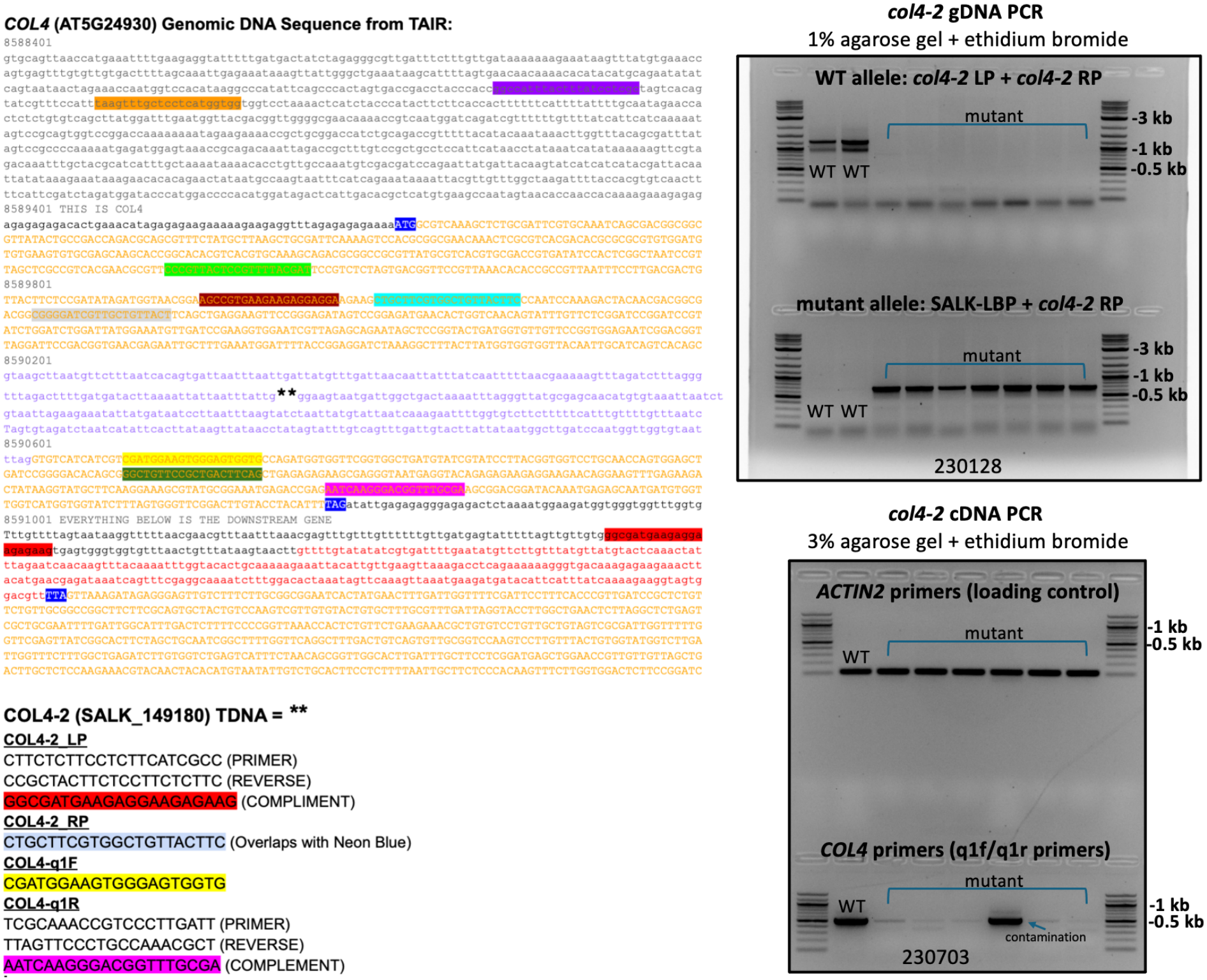
Isolation and mapping of the null *col4-2* T-DNA insertion allele. Mapping of primers against the *COL4* gene from TAIR is shown, and sanger sequencing of the T-DNA insert was performed to locate the T-DNA in the first intron of *COL4 (**\*\***)*. The intron is shown in purple, while exons are shown in gold. Gels confirming gDNA genotypes (homozygosity for T-DNA) and cDNA genotypes (loss of *COL4* signal in mutants) confirm *col4-2* as a null T-DNA allele. Primers in gels map back to primers highlighted in the COL4 gene schematic.

**Extended Data Figure 23:**
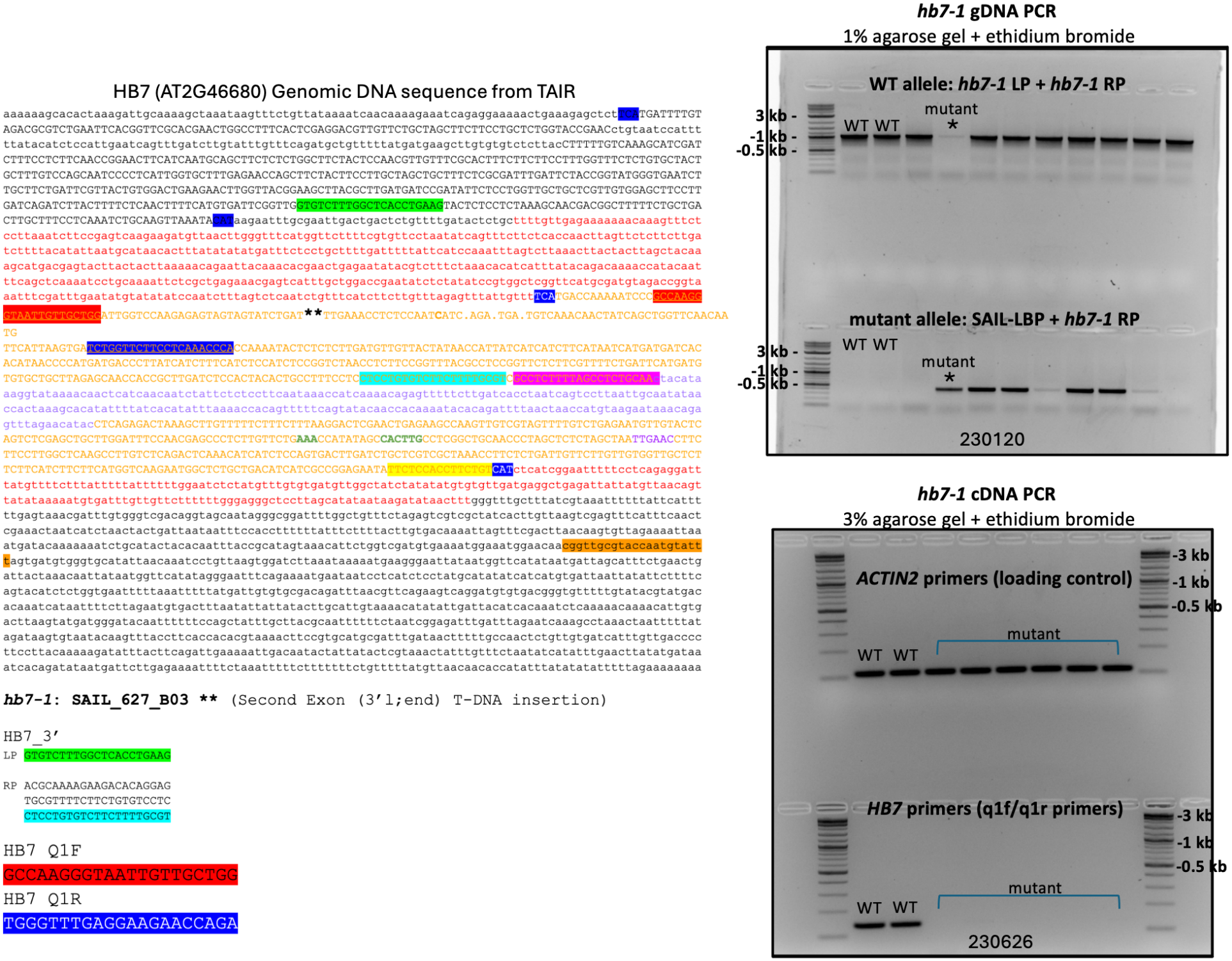
Isolation and mapping of the null *hb7-1* T-DNA insertion allele. Mapping of primers against the *HB7* gene from TAIR is shown, and sanger sequencing of the T-DNA insert was performed to locate the T-DNA in the second exon of HB7*(**\*\***)*. The exons are shown in gold, while the intron is shown in purple. Gels confirming gDNA genotypes (homozygosity for T-DNA) and cDNA genotypes (loss of *HB7* signal in mutants) confirm *hb7-1* as a null T-DNA allele. Primers in gels map back to primers highlighted in the HB7 gene schematic.

**Extended Data Figure 24:**
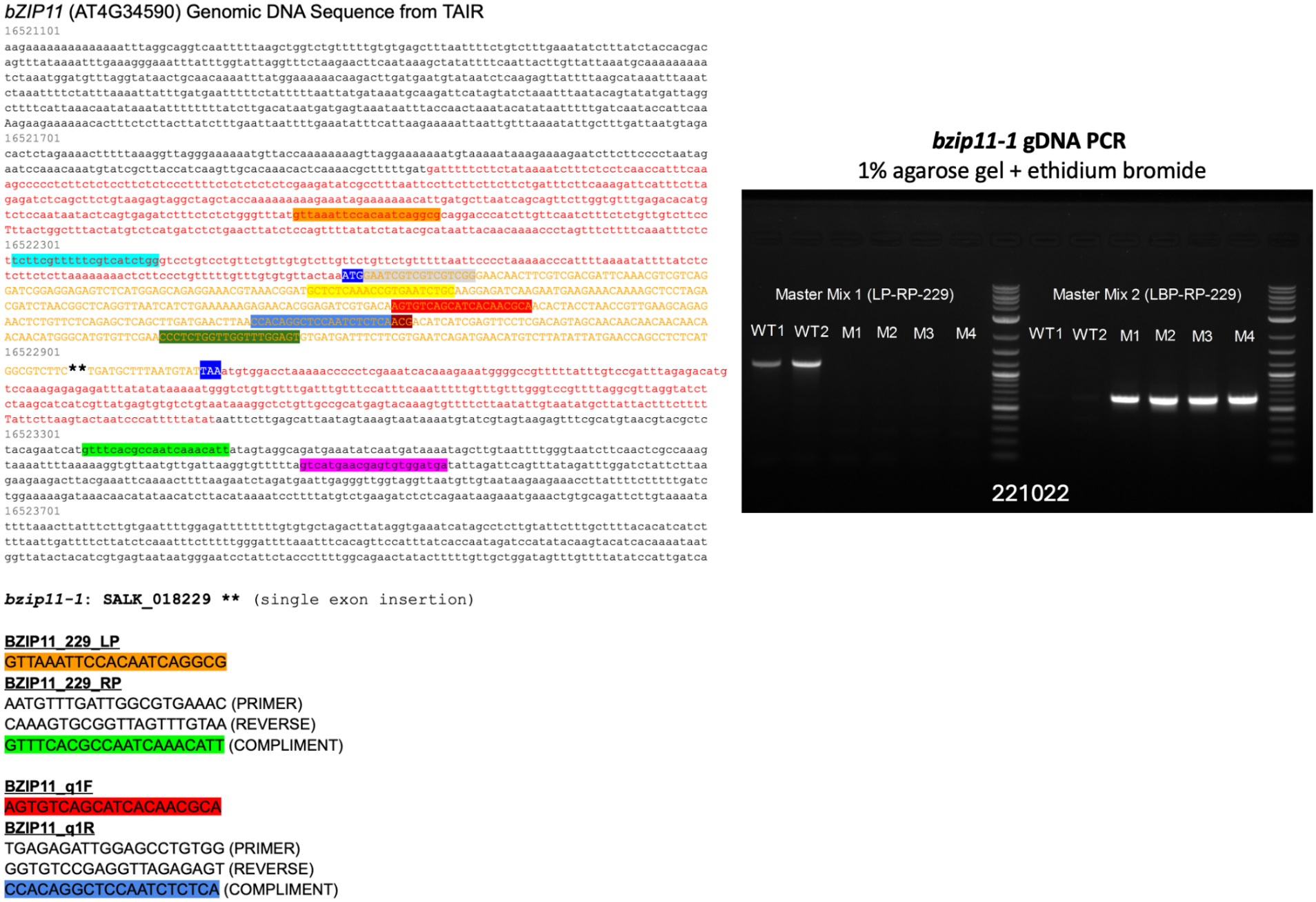
Isolation and mapping of the *bzip11-1* T-DNA insertion allele. Mapping of primers against the *bZIP11* gene from TAIR is shown, and sanger sequencing of the T-DNA insert was performed to locate the T-DNA in the first and only exon of bZIP11*(**\*\***)*. The exon is shown in gold. A gels confirming gDNA genotypes (homozygosity for T-DNA) is shown, meaning the sole exon of *bZIP11* is disrupted in *bzip11-1*. Primers in gels map back to primers highlighted in the bZIP11 gene schematic.

**Extended Data Figure 25:**
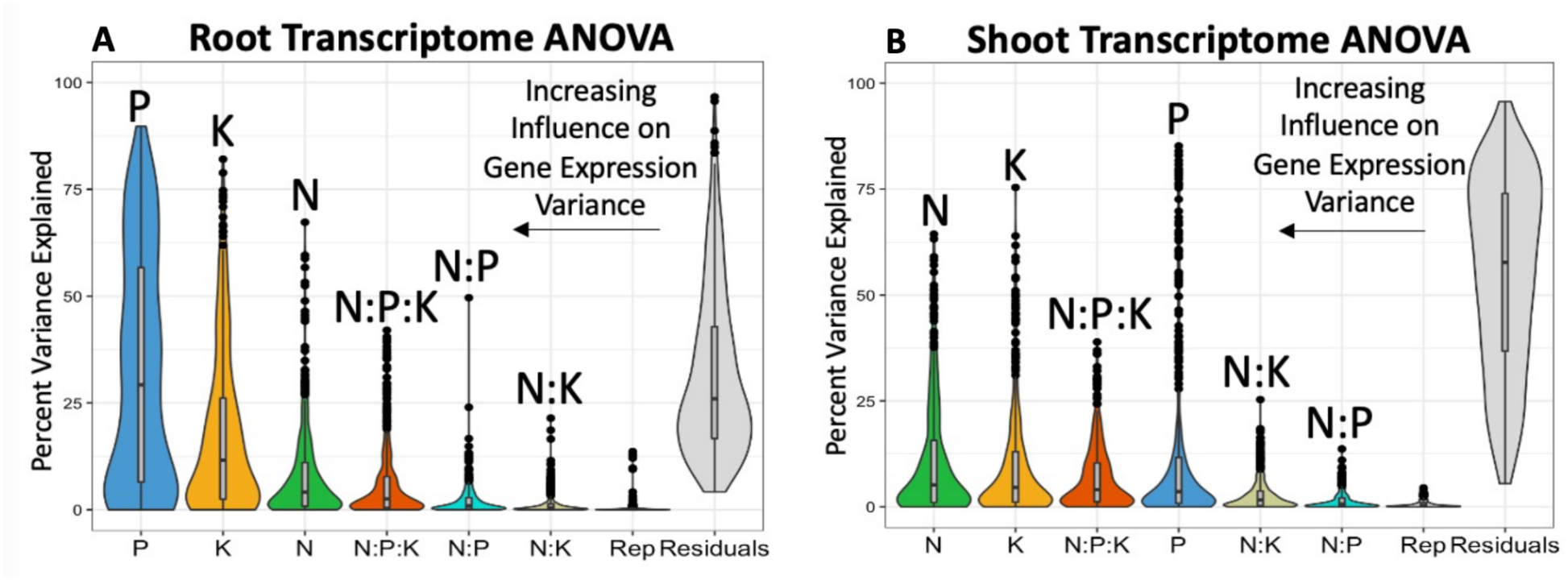
Arabidopsis roots and shoots incorporate NPK signals differently. The distribution of the percent variance explained by NPK treatments for the top 1000 most variable genes per tissue are shown, and ranked by means.

**Extended Data Figure 26:**
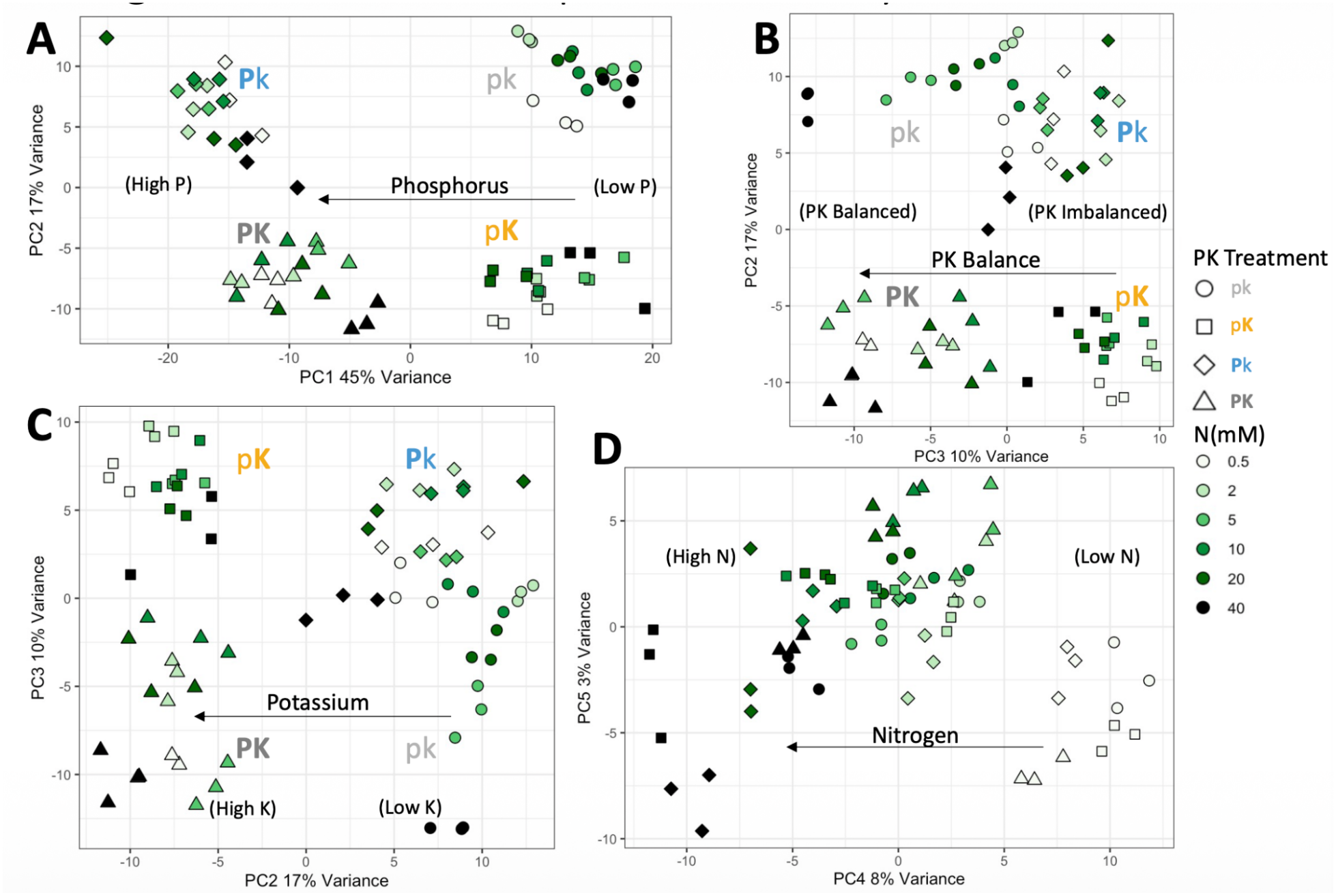
Arabidopsis root transcriptomes respond to N, P, and K signals. The full root transcriptome dataset is clustered using PCA, and labelled by nutrient condition, where color refers to N dose, and shape refers to PK treatment.

**Extended Data Figure 27:**
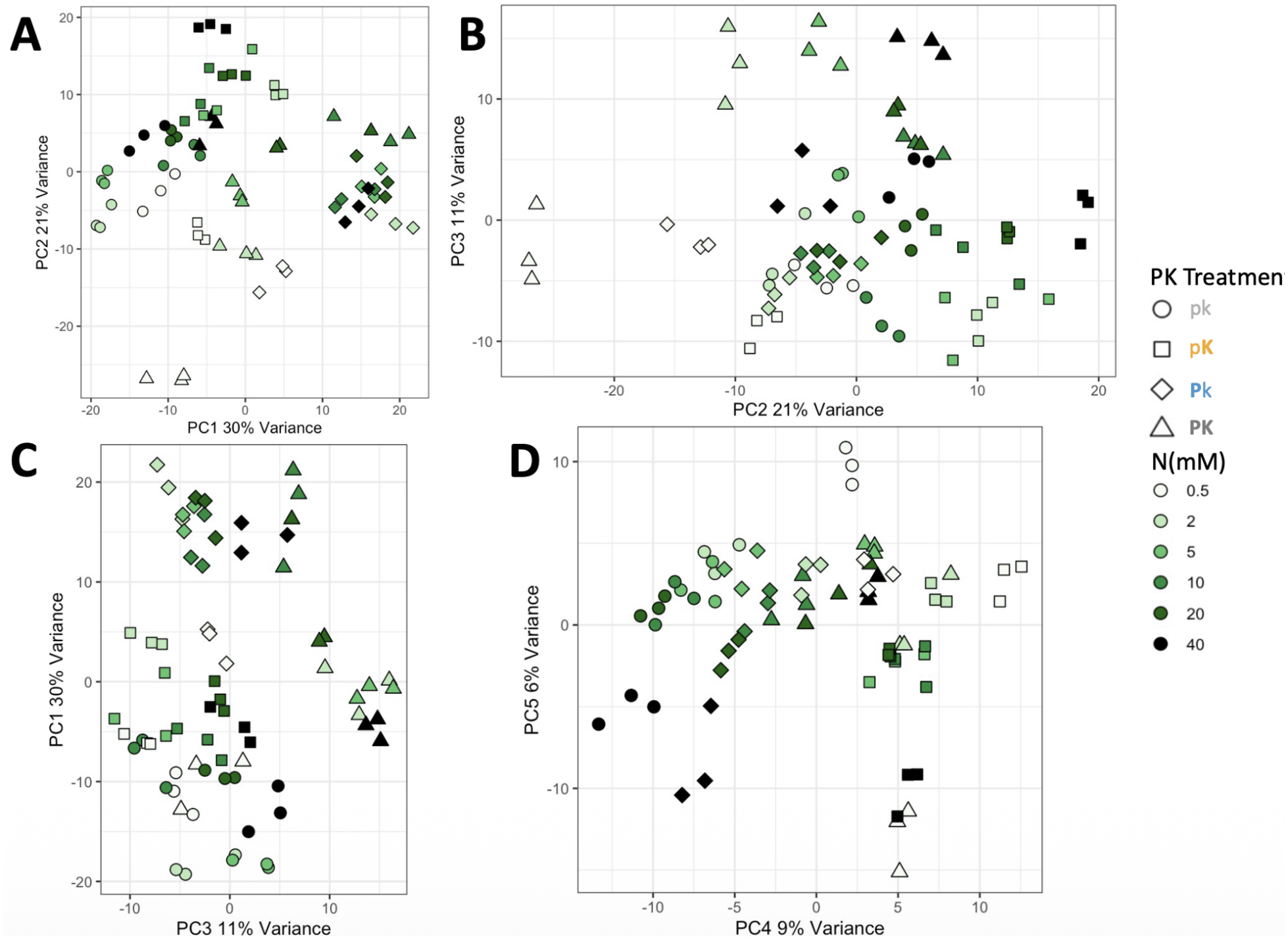
Arabidopsis shoot transcriptomes respond to N, P, and K signals. The full shoot transcriptome dataset is clustered using PCA, and labelled by nutrient condition, where color refers to N dose, and shape refers to PK treatment.

